# Relocation of a style-length determinant S-ELF3 from S-locus drives short-style homostyly and self-compatibility in common buckwheat

**DOI:** 10.64898/2026.12.15.774163

**Authors:** Sofia R. Prokopchuk, Nikolay N. Fesenko, Ivan N. Fesenko, Mikhail I. Schelkunov, Margarita A. Ezhova, Anna V. Klepikova, Aleksey A. Penin, Maria D. Logacheva

**Author notes:** Corresponding author: M. D. Logacheva. these authors contributed equally (Aleksey A. Penin, Maria D. Logacheva).

## Abstract

Heterostyly and self-incompatibility in common buckwheat (*Fagopyrum esculentum*) is governed by the hemizygous *S*-locus present in short-styled (thrum, SS) and absent in long-styled (pin, LS) plants. While the genetic basis of the deviation from this scheme is well known for long homostyle self-compatible accessions, the genetic mechanisms generating short homostyly (HS) remain poorly understood.

Here we investigate two accessions of common buckwheat, KK5 and KK8, characterized by short-style homostyly and self-compatibility using a combination of classic genetic experiments and *de novo* genome assembly and floral transcriptomics. We found that short homostyly in KK5 and KK8 is controlled by an allelic dominant factor that segregates independently of the canonical *S* locus and pairs LS-like pollen compatibility with thrum-like pistil compatibility. Comparative genome analysis involving KK5 and KK8 genomes as well SS and LS genomes revealed that this factor corresponds to a segment of S-locus, translocated to a different chromosome. This segment carries S-ELF3 - a gene that was earlier found to be responsible for the development of short styles in thrum floral morph. The canonical position of the S-locus has the structure similar to LS plants (deletion). Transcriptomics also supports the “chimeric” SS/LS-like nature of KK5 and KK8 flowers.

We propose a two-step evolutionary origin of these accessions via ectopic duplication in an ancestral SS plant followed by segregation onto an LS background. Thus, we demonstrate how structural disassembly and module relocation within the S-supergene provide a distinct route to self-compatible homostyly.

## Introduction

Heterostyly (distyly) is a genetically controlled polymorphism when a population consists of two types of plants that differ in flower morphology: long-style (LS), or pin, flowers (long style, short stamens, smaller pollen) and short-style (SS), or thrum, flowers (short style, long stamens, larger pollen). Occurrence of heterostyly in many different taxa is a well known example of the repeated emergence of the same phenomenon due to different genetic events (Barrett, 2002; Huu *et al*., 2016; Li *et al*., 2016; Potente *et al*., 2022). Heterostyly is known in at least 28 plant families (Barrett, 2002). Historically, the main objects for its study were representatives of *Primula* L. and, some later, *Fagopyrum* Mill. In *Primula*, floral type is found to be associated with a specific region in the genome called S-locus, or floral supergene; in thrum plants it is present on one homologous chromosome but absent in the other (hemizygous state), in pin plants it is completely absent. S-locus in *Primula* contains 5 genes, for two of which a causal link with floral traits was established (Huu *et al*., 2016, 2020a). In *Fagopyrum*, as was previously the case of *Primula*, using approaches based on morphological mutants the existence of three subgenes in the S-locus was proposed: the one that controls the pistil length (subgene G), the stamens length (subgene A) and the pollen size (subgene P) (Ernst, 1936; Fesenko, 1989). The dominant allele of the GPA supergene (the subunits are listed in random order) determines the SS flower type. Plants with LS flowers do not carry any functional variants of these subgenes (the genotype *gpa*) (Ernst, 1936; Li *et al*., 2016). Later studies involving transcriptome and genome analysis have supported the hemizygous model of S-locus in *Fagopyrum* and identified one of its components, corresponding to the subgene G - it is the gene S-ELF3, homologous to ELF3 gene of *A. thaliana* where it participates in transition to flowering and circadian gene regulation (Yasui *et al*., 2012; Fawcett *et al*., 2023). Genes corresponding to the subgenes A and P are not yet identified. Thus, despite similar genetic architecture, the exact genes that constitute S-locus differ between species. Heterostyly is a secondary system of cross-pollination that arises to replace the lost previous homomorphic system (sporophytic or gametophytic) (Gibbs, 1986). For buckwheat it was shown that heterostyly arose instead of the gametophytic incompatibility system (Fesenko & Fesenko, 2011). Despite strict genetic control and evolutionary advantages of heterostyly, in many heterostyle species homostyle accessions/populations are known (see e.g. Ganders *et al*., 1985; Shore & Barrett, 1985; Tamari *et al*., 2005; Liu *et al*., 2022; Mora-Carrera *et al*., 2023). Heterostyly and the transitions to homostyly were in the focus of researchers since Charles Darwin. This is a unique model which provides insights into the genetic and evolutionary mechanisms underlying the emergence, maintenance, and breakdown of complex reproductive systems in plants. Understanding of the genetic control of heterostyly and its transition to homostyly/self-compatibility has practical implications in plant breeding (see review in Zhang *et al*., 2023b). First, it can facilitate the development of self-compatible varieties which do not depend on pollinators to produce seeds. Self-compatible forms are also valuable in genetic mapping, facilitating the development of recombinant inbred lines. In genome editing, self-compatibility enables the rapid recovery of homozygous edited progeny without the need for additional crosses to a compatible pollination partner.

The genetic basis of homostyly and self-compatibility usually lies in the mutations of individual components of the S-supergene (Yasui *et al*., 2012; Yuan *et al*., 2019) though other genes, outside of the S-locus, can be involved (MATSUI *et al*., 2004). In buckwheat, the genetic basis is known only for long-style homostyly and this is a non-functionalization of S-ELF3, a G gene in the GPA model (Yasui *et al*., 2012; Fawcett *et al*., 2023). Based on the same model, the short-style homostyly coupled with self-compatibility would require the non-functionalization of both P and A genes.

Here we characterize two short (i.e. with short pistil and stamens) homostylous self-compatible accessions of common buckwheat *(Fagopyrum esculentum)* which were isolated from two distinct breeding sources. Using classic genetic methods and pollen tube germination tests we characterized the “behaviour” of pollen and pistil in these accessions and found the genetic basis of this trait by comparative genome and transcriptome analysis.

## Results

### Allelism test for KK5 and KK8 accessions

Two accessions, hereafter referred to as KK5 and KK8, are characterized by short-style homostyly (hereafter HS) and self-compatibility. KK5 was identified in breeding material derived from the Tatarstan Research Institute of Agriculture, whereas KK8 was found among plants of the cultivar “Bogatyr” in the Federal Scientific Centre of legumes and groat crops (Orel region, Russia). Given their similar deviations from the floral morphology typical of common buckwheat, we hypothesized that the trait in both accessions shares the same genetic basis. Indeed, in a cross between KK5 and KK8, all F1 and F2 plants exhibited exclusively the HS phenotype (11 F1 and 221 F2 plants analyzed). Thus, the genetic determinants of HS in KK5 and KK8 are allelic.

### Chromosomal localization of the genetic determinant of short-styled homostyly

To determine whether the genetic determinant of HS is allelic to the S-locus, we performed several genetic crosses. First, we crossed KK5 with HL1 and HL3, long-homostyle accessions determined by alleles of the heterostyly supergene located in linkage group 1 (Ohnishi, 1990; corresponding to chromosome 2 in our assemblies and in the assembly published by He *et al*., 2023). These alleles carry mutations in the G subgene (S-ELF3 gene; see Yasui *et al*., 2012; Fawcett *et al*., 2023), whereas the A and P subgenes remain functional. F1 hybrids between KK5 and either HL1 or HL3 develop thrum (SS) flowers. This demonstrates that KK5/8 carries a functional S-ELF3 gene (which determines the short style), which in combination with the functional dominant A allele inherited from HL1/HL3 produces the SS phenotype. When such F1 hybrids are crossed with pin (LS) plants, the progeny segregates into four phenotypic classes (Table 1). The presence of all four classes indicates that the genetic factor responsible for KK5/8-type homostyly can recombine with the heterostyly supergene. Thus, the KK5/8 homostyly determinant is not allelic to the heterostyly locus and behaves as an independently recombining genetic factor.

**Table 1.** Flower type segregations in hybrids of KK5 with long homostyle accessions HL1 and HL3.

| Hybrids (backcrosses) |  | Flower type |  |  |  |
| ♀ | ♂ | Thrum (SS) | HS | HL | Pin (LS) |
|---|---|---|---|---|---|
| pin | F<sub>1</sub>(KK5 × HL1) | 114 | 124 | 81 | 97 |
| pin | F<sub>1</sub>(HL3 × KK5) | 72 | 85 | 62 | 71 |
| F<sub>1</sub>(HL3 × KK5) | pin | 74 | 69 | 50 | 49 |

To gain further insight into the chromosomal localization of the HS determinant, we performed crosses with plants exhibiting the “thick leaf” (thl) phenotype. This phenotype, determined by a recessive allele of a single gene, manifests as thick, dark green leaves and cotyledons. Earlier, it was mapped to linkage group #7 (Ohnishi, 1990). The F1 progeny of the cross “thrum, thl × KK5, normal leaf” had normal leaves and segregated into thrum and short-homostylous (HS) plants with respect to floral phenotype. We then analyzed the F2 progeny of three HS F1 hybrids from the “thrum, thl × KK5, normal leaf” cross. In this F2 generation, the flower-type ratio was 165 HS: 43 pin (two plants could not be scored), which is consistent with monogenic dominant inheritance of homostyly (3:1, chi-square = 2.45; P = 0.12). For leaf type, the ratio was 166 normal: 44 thick leaf (3:1, chi-square = 1.83; P = 0.18), in agreement with the previously established monogenic recessive inheritance of the thl phenotype. However, the ratio of normal to thl plants differed markedly between HS and pin plants: it was 144:21 among HS plants, compared with 21:22 among pin plants. Because the homostylous parent carried the normal allele of the THL gene, this shows that THL and the genetic determinant of homostyly are linked, though not tightly. The recombination frequency between the homostyly locus and the thl marker in this experiment was estimated at 17.5% based on F2 analysis. Results of the test cross “pin, thl × thrum, F1” were as follows: the thrum: (HS + pin) ratio was 30:47 (1:1, chi-square = 3.75; P = 0.05), and the HS: pin ratio was 28:19 (1:1, chi-square = 1.72; P = 0.19). The normal leaf: thick leaf ratio was 44:33 (1:1, chi-square = 1.57; P = 0.21). Within each floral class, this ratio was 19:11 among thrum plants, 21:7 among HS plants, and 4:15 among pin plants. This cross also indicates linkage between the HS determinant and the THL locus, with a recombination frequency of 23.4%.

Similar results were obtained from the analysis of segregation patterns involving thl and KK8, congruent with the fact that short homostyly in KK8 and KK5 is caused by the same genetic factor. Analysis of “thl, pin × thrum F1 (thl × KK8)” crosses yielded the following results (Table 2): the thrum: (HS + pin) ratio was 71:72 (1:1, chi-square = 0.007; P = 0.93), and the HS: pin ratio was 37:35 (1:1, chi-square = 0.06; P = 0.81). The normal leaf: thick leaf ratio was 75:68 (1:1, chi-square = 0.34; P = 0.56). Within each floral class, this ratio was 34:37 among thrum plants, 29:8 among HS plants, and 12:23 among pin plants. In this cross, the recombination frequency between the homostyly locus and thl was 27.8%. Backcrosses “F1 (thl × KK8), thrum × pin thl” showed the following ratios: the thrum: (HS + pin) ratio was 172:159 (1:1, chi-square= 0.51; P = 0.47), and the HS: pin ratio was 90:69 (1:1, chi-square = 2.77; P = 0.10). The normal leaf: thick leaf ratio was 189:142 (1:1, chi-square = 6.67; P = 0.01); within each floral class, this ratio was 95:77 among thrum plants, 83:7 among HS plants, and 11:58 among pin plants. The recombination frequency between the homostyly locus and thl in this case was 11.3%. Differences in the estimates of recombination frequency observed in reciprocal crosses “thl, pin × thrum F_1_(thl × KK8)” and “F_1_(thl × KK8), thrum × pin thl” is presumably explained by heterochiasmy.

**Table 2.** Linkage of KK5/KK8 homostyly factor with *THL* locus.

| Hybrid generation | Leaves: normal |  |  | Leaves: thl |  |  | Rf, % |
|  | HS | Pin | Thrum | HS | Pin | Thrum |  |
|---|---|---|---|---|---|---|---|
| thl, pin × thrum F<sub>1</sub>(thl × KK5) | 21 | 4 | 19 | 7 | 15 | 11 | 23.4 |
| F<sub>2</sub> (thl × KK5) | 144 | 21 |  | 21 | 22 |  | 17.5 |
| thl, pin × thrum F<sub>1</sub>(thl × KK8) | 29 | 12 | 34 | 8 | 23 | 37 | 27.8 |
| F<sub>1</sub>(thl × KK8), thrum × pin thl | 83 | 11 | 95 | 7 | 58 | 77 | 11.3 |

### Compatibility behavior of pistils and pollen of KK5/8

We conducted a series of experiments to determine whether the short pistils of the KK5 and KK8 accessions exhibit incompatibility behavior similar to that of the thrum morph. In heterostylous *F. esculentum*, intraspecific crosses are conventionally classified as legitimate (pin × thrum or thrum × pin) and illegitimate (pin × pin or thrum × thrum). Legitimate crosses are compatible, whereas illegitimate crosses are typically incompatible during pollen tube growth. Pollen size differs between the two floral morphs, being smaller in pin flowers and larger in thrum flowers (Table 3). Pollen tube growth patterns also differ between the two types of illegitimate crosses. In pin × pin crosses, pollen tubes can grow over distances exceeding 1,000 μm. For comparison, in the legitimate thrum × pin cross, pollen tubes reaching the micropyle were 732–880 μm long (Table 3). Thus, reduced pollination success in pin × pin crosses is caused not by an active inhibition mechanism, but rather by growth arrest resulting from depletion of the reserves required to sustain further elongation in smaller pollen grains (Schoch-Bodmer, 1934; Fesenko, 1995; Feller *et al*., 2024). In thrum × thrum crosses, by contrast, pollen tubes are arrested within the stigma, and the mechanism underlying this rejection is less clear.

**Table 3.** Pollen tube lengths in different crosses of buckwheat.

| ♂ |  | ♀ |  |  |  |
| Morph, accession | Pollen size, μm<sup>3</sup>× 10<sup>3</sup> (range) | Pin | Thrum | KK5 | KK8 |
|---|---|---|---|---|---|
| Pin | 14.8 – 25.5 | 1036 – 1327 | 732 – 880 | 712 – 780 | 731 – 758 |
| Thrum | 35.5 – 56.6 | 1744 – 2398 | 112 – 134 | 55 – 101 | 87 – 104 |
| KK5 | 21.6 – 34.8 | 981 – 1148 | 757 – 835 | 720 – 779 | 728 – 763 |
| KK8 | 23.7 – 38.3 | 1022 – 1493 | 763 – 844 | 714 – 781 | 740 – 758 |
| C9139 | 21.5 – 31.0 | 909 - 1366 | 102 – 107 | 69 – 115 | 65 – 137 |

Pollen grains of KK5 and KK8 were 1.4 times larger than pin pollen (V = 28.5 ×10³ vs. 20.9 × 10³ μm³), but 1.7 times smaller than thrum pollen (V = 49.2 × 10³ μm³). Pollen from KK5 and KK8 was fully compatible with thrum pistils as well as with their own pistils (Fig. 1). The crosses thrum × KK5 and thrum × KK8 were fully compatible. Pollen tube growth in pin × KK5 crosses (tube length 981–1,148 μm) and in pin × KK8 crosses (1,022–1,493 μm) was comparable to that observed in the illegitimate pin × pin cross (1,036–1,327 μm). Thus, the compatibility behavior of pollen produced by KK5 and KK8 was similar to that of pin-morph pollen. In KK5 × thrum and KK8 × thrum crosses, the cytological patterns of incompatibility matched those observed in the thrum × thrum combination (early arrest of pollen tube growth; Fig. 1d). Thus, the compatibility behavior of the short pistils of KK5 and KK8 was identical to that of the thrum morph in intraspecific crosses. To further characterize the pistils of KK5 and KK8, we performed crosses with the closely related species *Fagopyrum homotropicum*, which produces long-styled homostylous flowers and is self-compatible due to a mutation in an S-ELF3 homolog (Yasui *et al*., 2012; Fawcett *et al*., 2023). When *F. homotropicum* accession C9139 was crossed with KK5 and KK8 (KK5/8 as the female parent), C9139 pollen tubes arrested within the stigma of KK5 and KK8 after growing approximately 100 μm (Fig. 1d; Table 3). A similar arrest was observed in the thrum × C9139 cross (Fig. 1d; Table 3), further highlighting the similarity between KK5/8 and thrum pistils.

**Fig. 1.**
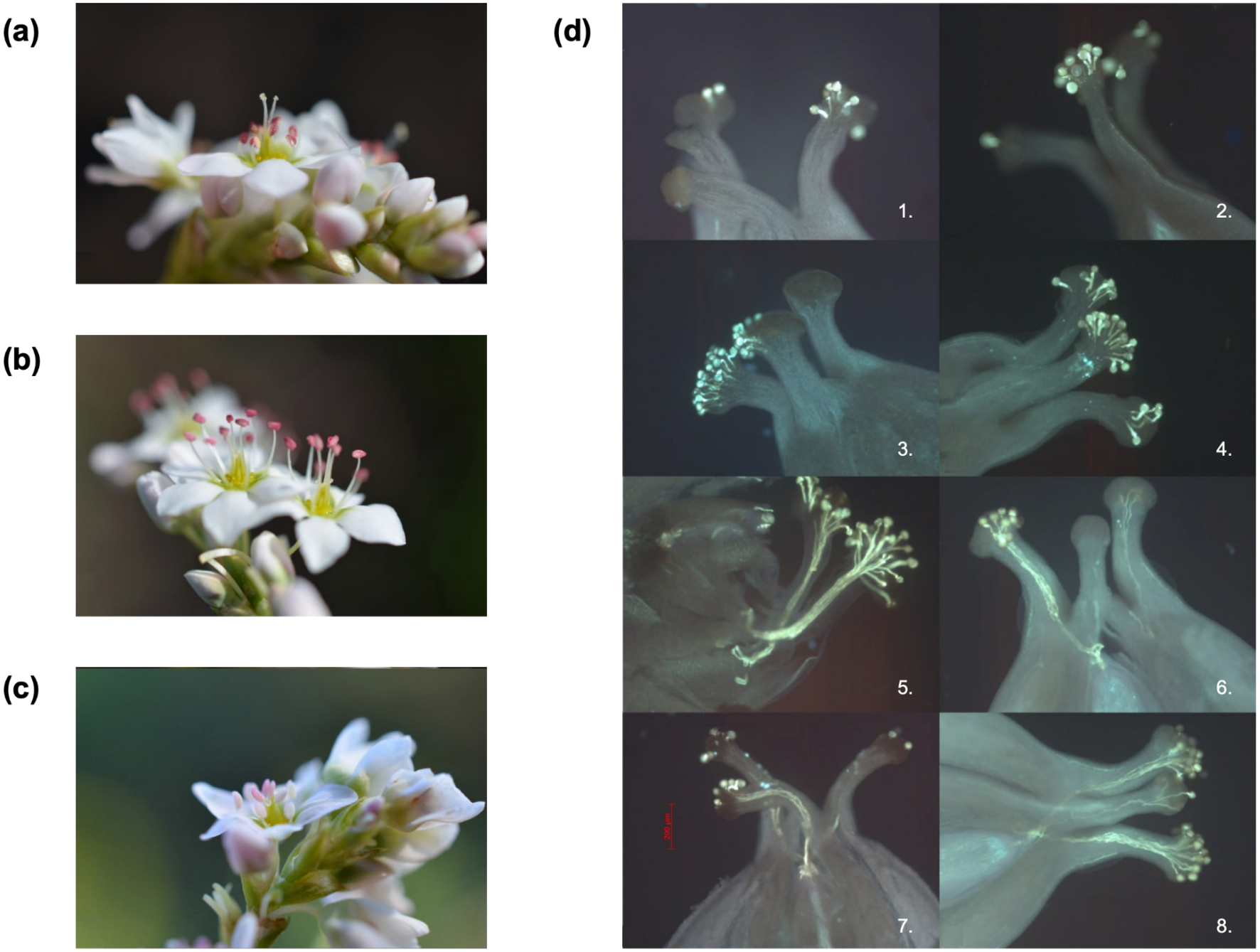
Flower morphology and pollination compatibility in *Fagopyrum esculentum.* **(a)** Pin, **(b)** thrum, and **(c)** KK5 flowers of F. esculentum (flower diameter: 8–9 mm). **(d)** Microscopic observation of pollen tube growth following different pollination treatments: (d, 1) thrum × thrum, (d, 2) KK8 × thrum, (d, 3) thrum × C9139, (d, 4) KK8 × C9139, (d, 5) thrum × KK5, (d, 6) KK8 (self-pollination), (d, 7) thrum × KK8, and (d, 8) KK8 × pin. Scale bar: 200 µm

By contrast, in the pin × C9139 cross, pollen tubes reached lengths of 909–1,366 μm (Table 3). This rejection response was previously shown to be controlled by a gametophytic incompatibility gene whose pistil-side effect was detected only in the thrum morph of *F. esculentum* (Fesenko & Fesenko, 2011). Thus, the incompatibility gene responsible for rejecting C9139 pollen tubes acts not only in the short pistils of the thrum morph of *F. esculentum*, but also in the short pistils of homostylous lines reported here.

### Genomic organization of short homostyle accessions

To gain insight into the genetic basis of homostyly in KK8 and KK5, we generated whole-genome assemblies for both accessions, as well as for the short-style, outcrossing (thrum, SS) accession *Fagopyrum esculentum* ssp. *ancestrale* (hereafter SS-Fea). The KK8 genome assembly was reported previously (Gunko *et al*., 2025). All assemblies were generated from Oxford Nanopore Technologies (ONT) long reads complemented with data on chromatin conformation. All three genomes were structurally annotated, and sequencing, assembly, and annotation statistics are presented in Tables 4 and S1.

**Table 4.** Genome assembly and annotation statistics for *Fagopyrum esculentum* accessions *Fagopyrum esculentum* ssp. *ancestrale* (Fea), KK8, and KK5.

| Assembly | SS-Fea | KK8 | KK5 |
|---|---|---|---|
| Total assembly size (Gb) | 1.179 | 1.189 | 1.237 |
| Chromosome-level scaffolds | 8 | 8 | 8 |
| Unplaced scaffolds | 75 | 56 | 16 |
| Scaffold N50 (bp) | 153,118,579 | 151,650,717 | 157,145,289 |
| Chromosome-anchored sequences (%) | 99.3 | 98.7 | 99.2 |
| BUSCO (Eudicots, 2326 genes) | C:94.3% [S:87.1%,D:7.2%], F:1.1%,M:4.6% | C:94.4% [S:87.3%,D:7.1%],F:1.2%,M:4.4% | C:94.1% [S:85.6%,D:8.5%],F:1.5%,M:4.4% |
| BUSCO (Viridiplantae, 425 genes) | C:99.5% [S:95.5%,D:4.0%],F:0.2%,M:0.3% | C:98.8% [S:94.6%,D:4.2%], F:0.9%,M:0.3% | C:99.5% [S:95.3%,D:4.2%],F:0.0%,M:0.5% |
| Annotation | SS-Fea | KK8 | KK5 |
| Total gene number | 28,703 | 29,385 | 28,852 |
| Single-exon genes (%)* | 21 | 21 | 20 |
| Average gene length (bp)* | 3480 | 3047 | 3457 |
| Average number of exons per gene* | 5.1 | 5 | 5.1 |
| BUSCO (Eudicots, 2326 genes)** | C:93.3% [S:85.3%,D:8.0%],F:0.6%,M:6.1% | C:94.6% [S:86.3%,D:8.3%],F:0.3%,M:5.1% | C:94.2% [S:85.6%,D:8.6%],F:0.3%,M:5.4% |
| BUSCO (Viridiplantae, 425 genes)** | C:98.3% [S:94.8%,D:3.5%],F:0.5%,M:1.2% | C:98.6% [S:95.5%,D:3.1%],F:0.5%,M:0.9% | C:98.6% [S:94.6%,D:4.0%],F:0.5%,M:0.9% |

*\*Metrics were calculated excluding untranslated regions (UTRs)*
*\*\*C, complete BUSCOs; S, single-copy; D, duplicated; F, fragmented; M, missing.*

The distribution of different genome components (genes, repeats) is similar between accessions and with previously published buckwheat genome assemblies (Figs 2, S1). Chromatin contact maps show high congruence with the assembly, with no gaps in contact density that indicate misassembly (Fig. S2).

**Fig. 2.**
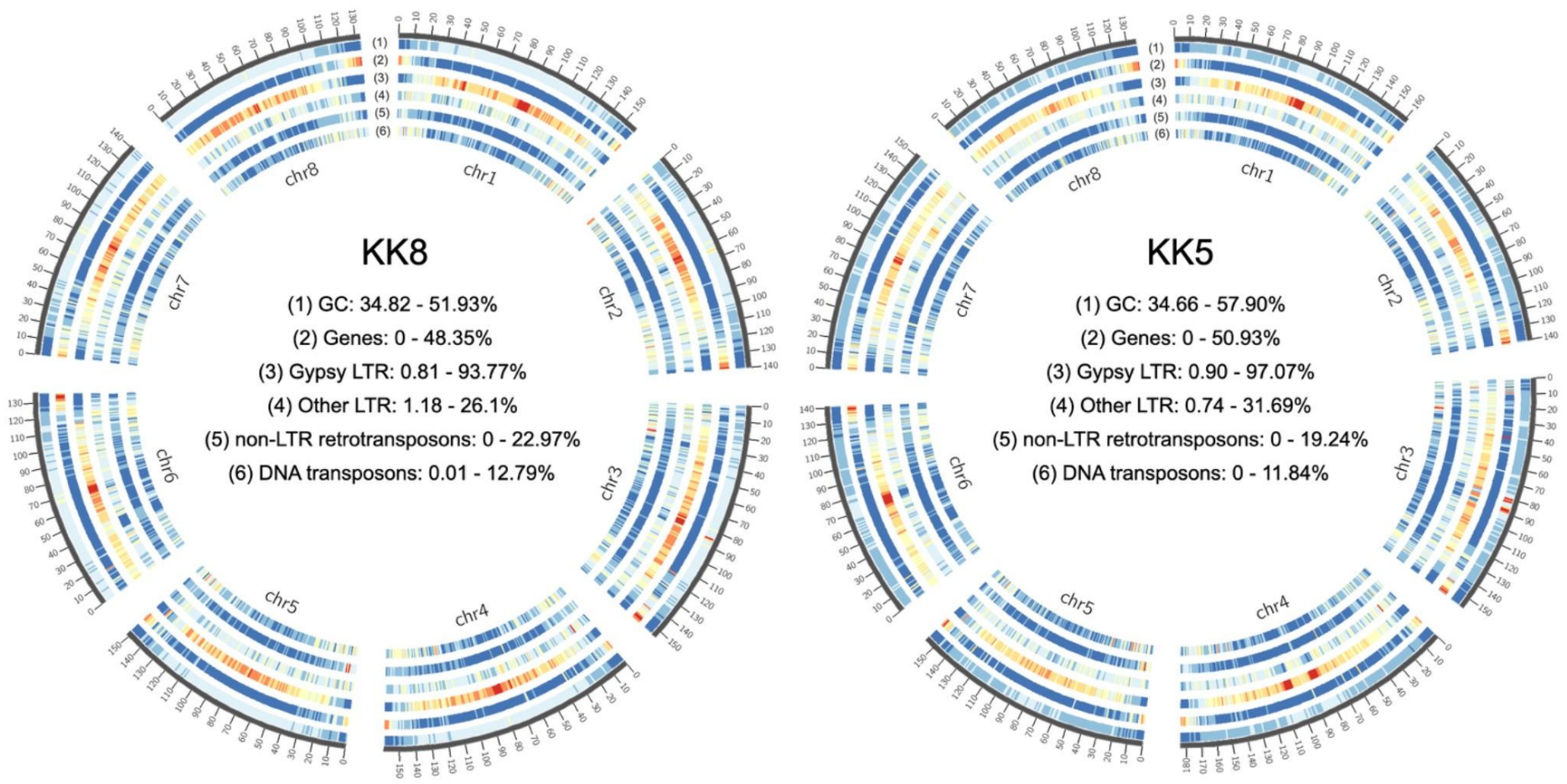
Circos plots of different genomic tracks for KK8 and KK5 genomes (for Fea, see Fig. S1). Heatmaps show track density in 1-Mb bins ranging from lowest (dark blue) to highest (dark red): **(1)** GC content per chromosome; **(2)** gene density distribution; **(3)** *Gypsy* LTR retrotransposons distribution; **(4)** other LTR distribution; **(5)** non-LTR retrotransposons distribution; **(6)** DNA transposons distribution. The range for each track is indicated inside the plots.

### Structure of the S-locus in heterostylous and homostylous buckwheat lines

In order to gain insight into the structure of the S-locus in HS accessions we first defined its boundaries in the *S*- and *s*-haplotypes. To do this we aligned the genome of SS-Fea with scaffold 21180 which corresponds to *s* haplotype (Fawcett et al. 2023, here and further *s*-scaffold). Earlier studies (Fawcett *et al*., 2023) placed the region containing the S-locus within the 55.66–59.13 Mb interval of chromosome 2 (coordinates given according to the SS-Fea assembly; chromosome numbering follows He *et al*., 2023; Gunko *et al*., 2025) (Fig. 3a, c). We narrowed down the boundaries of the S-locus compared with those established by (Fawcett *et al*., 2023). Those authors identified flanking border genes - a left border gene (hereafter “border green”, gene ID FesPL4_r1.1_Chr1.g191810.1) and a right border gene (hereafter “border pink”, gene ID FesPL4_r1.1_Chr1.g199860.1) - defined as the genes immediately adjacent to the S-locus that do not belong to it. We identified the corresponding genes in our SS-Fea assembly (Fesc_anc_g4722 for the left border and Fesc_anc_g4732 for the right border). However, inspecting the alignment within these boundaries revealed additional genes shared between SS-Fea and the *s*-scaffold. On the right side, there is a gene Fesc_anc_g4731 (hereafter “border purple”) which maps to 59,140,410–59,143,247 bp on chromosome 2 of SS-Fea and to 5,372,426–5,369,589 bp on the *s*-scaffold (see Fig. 3a). With the left border the situation is more complex (see Fig. 3a, b). We found the gene (gene ID Fesc_anc_g4724), which is present both in *s*-scaffold (4,530,915–4,527,191 bp) and in the SS-Fea (chr2:55,660,286–55,664,004 bp). In SS-Fea it is the most adjacent to S-locus, all other genes located to the right of it are not found in *s*-scaffold and are thus a part of S-locus. In *s*-scaffold, however, its position differs: it lies further from the S-locus, while three other genes are located to the right of it. Thus the gene order in *s*-scaffold is as follows: g4724, g4722, g4721 and g4720 while in SS-Fea it is g4720 (termed gene X on Fig. 3), Fesc_anc_g4721 (gene Y), Fesc_anc_g4722 (here and further we termed this gene “border green”) and Fesc_anc_g4724 (here and further “border aqua”). Thus the sequences typical for LS and SS samples in the region of S-locus differ not only by the presence of S-locus genes but also by the inversion. This might be either the manifestation of divergence between Fea and cultivar being the source of *s*-scaffold or a pattern typical for all LS and SS plants. In order to gain insight into it, we inspected the gene order in the genome assembly of *s*-haplotype reported by Hess et al 2026a (designated there Tuka_h2, corresponding to a haplotype of LS plant of cultivar Devyatka). It is the same as in the s-scaffold reported in Fawcett et al. study. Vice versa, S-scaffold (scaffold 2156 from the same study) retains the same order of border genes as SS-Fea (Fig. S3). Thus, all data available by now suggest that *s* and *S* haplotypes differ not only by the presence of S-locus genes but also by an inversion near its border (though it is yet to be checked on larger sampling).

**Fig. 3.**
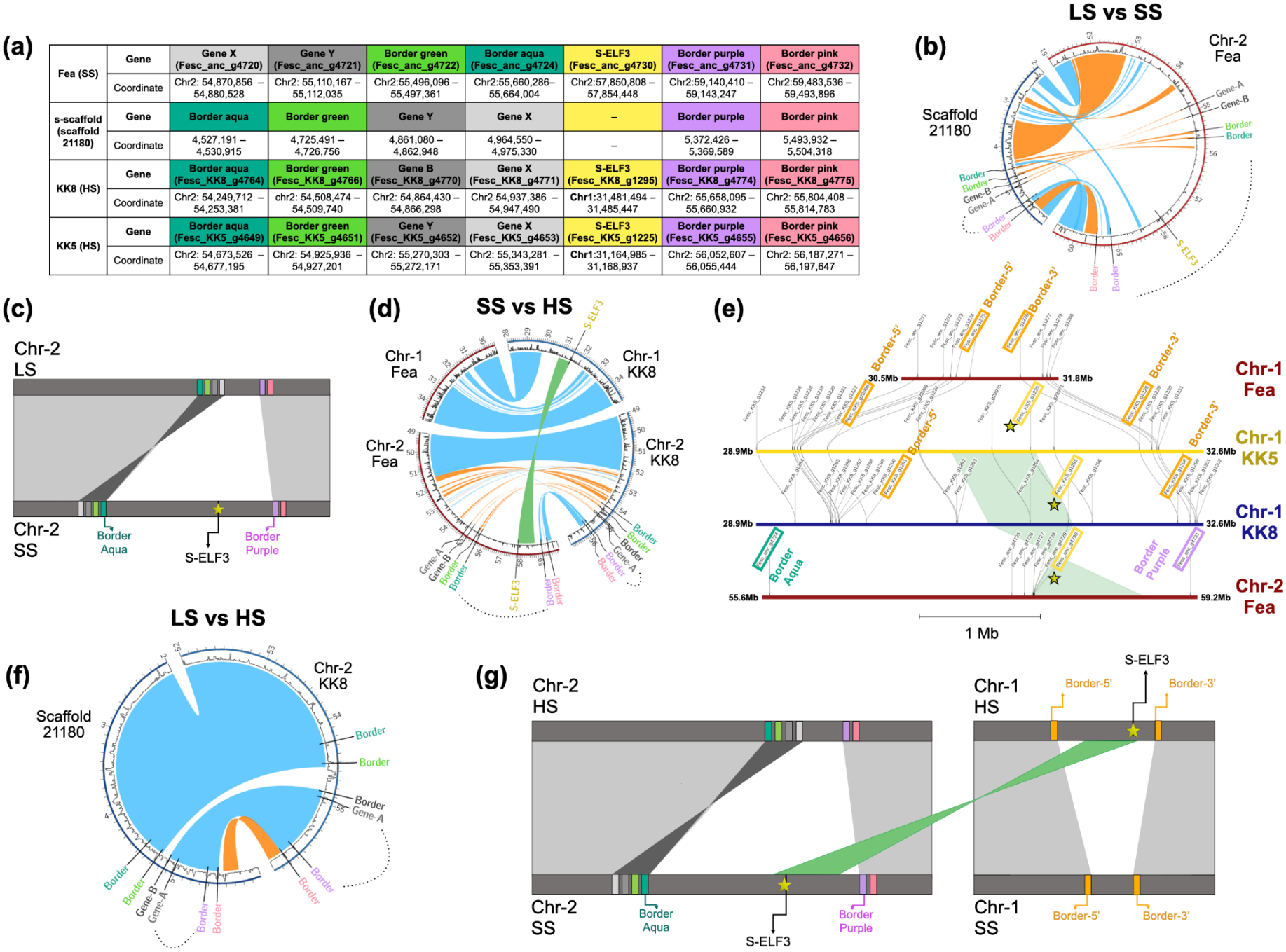
Structural comparison of the *S*-locus region across *Fagopyrum esculentum* morphs and lines (Fea [SS], s-scaffold 21180 [LS], KK8 [HS], and KK5 [HS]). **(a)** Genomic coordinates and gene IDs of *S*-locus border and flanking genes across accessions. Extended version in Fig. S3 **(b)** Circos plot of minimap2 alignments between s-scaffold (2–6 Mb) and Fea chromosome 2 (51–60.5 Mb). **(c)** Schematic comparison of the target region on chromosome 2 between SS and LS, showing flanking border genes and collinear homologous blocks (grey). **(d)** Circos plot of minimap2 alignments between Fea (chromosome 1, 29.5–35 Mb; chromosome 2, 49–60 Mb) and KK8 (chromosome 1, 28–35 Mb; chromosome 2, 49–57 Mb), with a corresponding plot for KK5 in Fig. S5a. **(e)** Gene-based collinearity across chromosome 1 target regions of KK5 and KK8 compared with chromosome 1 and chromosome 2 of Fea; orange boxes mark outermost orthologous border genes at the insertion boundaries, asterisks indicate *S-ELF3*, grey links connect genes within the same orthogroup, and green shading indicates the translocation segment. Exact gene coordinates are provided in Table S2. **(f)** Circos plot of minimap2 alignments between s-scaffold (2–6 Mb) and KK8 chromosome 2 (52–56 Mb), with a corresponding plot for KK5 in Fig. S5b. **(g)** Detailed schematic of the gene arrangement and translocation between HS and SS across chromosomes 1 and 2, illustrating *S*-locus border genes (Gene X, Gene Y, green, aqua, purple, and pink borders) and *S-ELF3* (yellow/asterisk). On chromosome 1 of the HS line, the translocated region is flanked by orange 5′ and 3′ borders (Border-5’and Border-3’). In (b), (d), and (f), blue and orange lines denote direct and inverted alignments, respectively (alignments < 10 kb filtered out), and outer histograms show total repeat density (RepeatMasker) in 10-kb bins.

For the current study we defined S-locus to be located within the region 55,664,004– 59,140,410 of chromosome 2 (that is, between border aqua and border purple, Fig. 3c). This region, 3,476,406 bp in size, contains 6 annotated genes, including S-ELF3, and all these genes are absent in the *s*-scaffold supporting that they are a genuine part of S-locus.

Next we examined the structure of S-locus in KK5 and KK8. Whole-genome alignments of KK5 and KK8 against the SS-Fea assembly showed that the genomes are largely collinear (Fig. S4); however, one region from chromosome 2 of SS-Fea aligns to the chromosome 1 in both HS lines. To examine this rearrangement in more detail, we visualized the alignment of chromosome 1 and 2 regions between the HS lines and SS-Fea (Figs 3d, S4, S5a). It shows that the region spanning 57.81–58.77 Mb of chromosome 2 in SS-Fea aligns to a ∼700 kb region of chromosome 1 in KK8 (30.82–31.52 Mb) and KK5 (30.51–31.20 Mb) (Figs 3d, S5a). The S-ELF3 gene lies within this region and is thus located on chromosome 1 in both HS lines (see Fig. 3a for coordinates) being absent in its canonical location on chromosome 2. This region represents only part of the S-locus and does not carry any other genes present in the S-locus of SS-Fea, besides S-ELF3. The alignment of homologous regions of chromosomes 1 in SS-Fea and KK8/5 around this insertion however shows that the larger segment (around 2.58 Mb) of KK8/5 genomes does not have similarity with chromosome 1 of SS-Fea (Figs 3d, S5a). Aside from the ∼700-kb segment showing similarity to the *S*-locus, this repeat-rich region lacks unique BLAST hits to either corresponding region in the SS-Fea genome (filtered at ≥80% sequence identity). Such structure presumably reflects the divergence within the buckwheat pangenome: the regions of chromosome 1 adjacent to the insertion from S-locus might be unique to some cultivars of buckwheat and do not have homology in the Fea genome. However, alternative explanations implying divergent structure of S-locus, are possible. In order to understand the origin of this 2.58 Mb region we identified the border genes for it (defining them as ones that are present in chromosome 1 in both KK8/5 and SS-Fea and are closest to it). These are the genes border-5’ (Fesc_anc_g1275, Fesc_KK5g28968, Fesc_KK8_g1291) and border-3’ (Fesc_anc_g1276, Fesc_KK5g1228,Fesc_KK8_g1298), see Fig. 3e and Table S2.

We aligned the region between the border genes in KK8 and KK5 against other published *Fagopyrum esculentum* assemblies (He *et al*., 2023; Hess *et al*., 2026a). We found that in certain cultivars, specifically Tussi and Devyatka, assembled by Hess *et al*. (2026a,b) as haplotypes of their hybrid Tuka (Tuka_h1 and Tuka_h2, respectively) sequence similarity extends substantially further than in SS-Fea (Fig. S6). This shows that the regions that do not have similarity to SS-Fea are an integral part of the chromosome 1 typical for certain groups of cultivated buckwheat (one of the haplotypes, Devyatka, is a Russian cultivar so its low divergence with KK8/5 is expected). This analysis, involving cultivars of buckwheat along with SS-Fea, enables us to better delineate the insertion size at ∼700 kb.

As for the chromosome 2 in KK5 and KK8, the structure of the region of S-locus corresponds to that of LS rather than of SS plant (Fig. 3f). In particular, we do not observe any components of the S-locus found in SS-Fea, between border genes. The region between border genes is shorter in KK8 (710,605 bp) and KK5 (699,216 bp) compared to SS-Fea (3,476,406 bp). This difference is similar to the difference between SS-Fea (3,476,406 bp) and LS plants (397,096 bp). Also, in KK5 and KK8 we observe the same inversion on the left side of the locus as in LS plant: collinearity with SS-Fea is disrupted, and the genes are in the order border aqua, border green, Gene Y and Gene X (Figs 3g, S5b). All these facts emphasize that S-locus in HS plants is derived from LS, not SS plants. The region between S-locus border genes in KK8/5 is however longer than in s-scaffold due to the presence of ∼ 300 Kb repeat-rich region (Fig. 3f).

The fact that KK5 and KK8 demonstrate similar rearrangements of the S-locus raises a question of whether they are independent or share common origin. We argue for the latter: the translocated region lies between the same genes in KK5 and KK8 (Fig. 3e). Besides the same location, translocated regions in KK8 and KK5 have very high sequence similarity (99%, Fig. S6f) suggesting that a single event gave rise to this non-canonical structure and location of S-locus. In order to find out whether KK8 and KK5 share recent ancestry we performed the analysis of SNP density in KK5 and KK8 (Fig. S7). This reveals extensive regions with nearly zero SNP density (per 2 Mb, step 400 kb) on chromosomes 1, 4, 6 and 7 indicating recent common ancestry of these regions. These regions include the translocated region indicating that it did not arise independently in the two accessions but originated from a common ancestor. Other genomic regions show higher differences (0.54% on average) demonstrating that accessions still have different genetic background along with identical, supporting that they are not just the different naming of the same accession.

To confirm that the structural rearrangement that we found in KK5 and KK8 is not an assembly artefact, we examined long-read mapping across the region and breakpoint junctions (Fig. S8) alongside genome-wide chromatin contact maps (Fig. S2) in both KK5 and KK8. Continuous read support across the junctions and the absence of coverage drops on contact maps confirm the reliability of the assembled structure.

### Transcriptome analysis

To characterize short-styled homostyly (HS) at the molecular level and examine how its floral phenotype is realized, we profiled gene expression in heterostylous LS and SS plants alongside HS accessions using the SS-Fea reference genome annotation (here and further we will mention gene IDs without “Fesc_anc_” prefix used in earlier sections). First, we examined the expression of border genes (both those reported by Fawcett *et al*. (2023) - border green, g4722; border pink, g4732, and the refined boundaries identified here - border aqua, g4724; border purple, g4731) and S-ELF3 (Fig. S9). All four border genes were robustly expressed across all genotypes and organs examined. By contrast, S-ELF3 transcripts were absent in LS samples but specifically accumulated in inflorescences and flowers of SS plants as well as both KK8 and KK5, confirming that the ectopically relocated S-ELF3 copy on chromosome 1 remains transcriptionally active.

Comparison of heterostylous morphs (LS vs SS) identified 618 differentially expressed genes (DEGs) in inflorescences (170 upregulated and 448 downregulated in LS relative to SS) and 707 in flowers (413 upregulated and 294 downregulated), of which 182 DEGs were shared between organs, whereas 436 (70.6%) were unique to inflorescences and 525 (74.3%) to flowers (Fig. S10a, Table S3). Gene Ontology (GO) enrichment and clustering of enriched terms using GOMCL (Wang *et al*., 2020a) revealed a prominent enrichment of actin-cytoskeleton organization and filament dynamics as well as carbohydrate catabolism and extracellular-region terms among genes downregulated in LS inflorescences. No enriched terms were found among upregulated inflorescence genes. In flowers LS-upregulated genes were enriched for secondary, carbohydrate, and glutathione metabolism and LS-downregulated genes for developmental and anatomical structure maturation (Table S4).

Pairwise comparisons of the HS plants against SS and LS yielded much larger total DEG sets: KK8 showed 3,440 (1,257 up, 2,183 down) and 2,710 (1,206 up, 1,504 down) DEGs relative to SS and LS in inflorescences, and 3,375 (1,761 up, 1,614 down) and 3,158 (1,674 up, 1,484 down) in flowers (Figs. S10b, c; Table S3). In KK5 inflorescences exhibited fewer DEGs - 1,137 relative to SS and 913 relative to LS but these DEGs overlapped substantially with the corresponding KK8 sets (787 shared DEGs vs. SS, Fig. S10d; 548 shared DEGs vs. LS, Fig. S10e). Genes downregulated in KK8 inflorescences relative to SS showed enrichment for the actin cytoskeleton (similar to genes downregulated in LS relative to SS), regulation of pollen-tube growth, cell-wall metabolism and other metabolic processes. Some, but not all, of these enrichments were recapitulated in the KK5 vs SS comparison, reflecting their functional similarity and common ancestry (Table S4). Most of the comparisons were dominated by broad categories such as secondary/terpenoid metabolic, oxidoreductase, sucrose-transport, and hormone-related (jasmonate, gibberellin, and abscisic acid) processes (Table S4) reflecting accession-level genetic background divergence rather than floral morph identity.

Because HS plants combine LS-like stamen and pollen traits (absence of non-*S-ELF3* S-locus components) with SS-like short styles and female incompatibility with thrum-type pollen (presence of active *S-ELF3*), we separated morph-associated transcriptional programs from genetic-background noise by partitioning HS DEGs into directional LS-like and SS-like profiles (Table S5). LS-like genes were defined as DEGs changing in the same direction in both HS vs SS and LS vs SS comparisons, whereas SS-like genes changed in the same direction in both HS vs LS and SS vs LS comparisons (these categories describe directional correspondence, can overlap, and do not imply equal expression levels). In KK8 inflorescences, 383 genes were LS-like and 163 were SS-like; in KK8 flowers, the corresponding subsets comprised 293 and 287 genes (Fig. S11). After accounting for minor within-organ overlap between the two directional profiles (five genes in inflorescences and seven in flowers), the combined LS-like and SS-like sets (541 unique genes in inflorescences and 573 in flowers) captured 87.54% of all 618 LS vs SS inflorescence DEGs and 81.05% of all 707 LS vs SS floral DEGs (Fig. S11). This emphasizes that the KK8 floral transcriptome is organized as a composite of LS-like and SS-like expression modules. Since KK8 and KK5 carry the same translocation and share the same floral morphology we expect genes causatively linked with short-styled homostyly to be differentially expressed in both KK8 and KK5 relative to heterostylous morphs. Cross-validation using KK5 inflorescences yielded 267 LS-like and 108 SS-like DEGs that overlapped strongly with the KK8 profiles (221 shared LS-like DEGs, Fig. S10f; 73 shared SS-like DEGs, Fig. S10g; Fig. S12, Table S5). Notably, 184 LS-like downregulated genes were shared between KK5 and KK8 inflorescences (89.3% of the KK5 LS-like downregulated set; Fig. S10f), and this conserved core retained robust GO enrichment for actin filament organization, actin binding, and actin filament bundle assembly, whereas no other shared directional subsets showed significant GO overrepresentation (Table S6). Inspection of individual genes within the SS-like and LS-like sets shared between KK8 and KK5 (Figs. S10f, g; Table S5) revealed genes linked to stamen, pollen, and pistil differentiation. In particular, the LS-like downregulated set contained four homologs of pollen-specific LIM-domain protein SF3 involved in tapetum/pollen development, actin bundling, and pollen-tube growth (Baltz *et al*., 1992; Papuga *et al*., 2010, - g8862, g17948, g20989, g23910), pollen cell-wall and tapetal regulators including g23093 (homolog of the microspore-separation polygalacturonase QUARTET 3, QRT3; Rhee *et al*., 2003a) and g24049 (GLOX1-like), buckwheat homologs of the *Turnera* S-locus genes *YUC6* (g3993) and *SPH1* (g20259) (Shore *et al*., 2019a), and a homolog of EMBRYO SAC DEVELOPMENT ARREST 2 (EDA2, g24629) essential for female gametophyte development (Pagnussat *et al*., 2005). Following from the model of how the S-locus determines heterostyly, this fraction of genes represents targets upregulated, directly or indirectly, by S-locus genes other than S-ELF3. Conversely, the SS-like upregulated set included *S-ELF3* itself and the polygalacturonase gene *FePG1* (g18465) which was previously shown to be preferentially expressed in SS relative to LS styles (Yasui *et al*., 2012; Takeshima *et al*., 2019), together with homologs of the growth-arrest and negative growth regulators DRM1 (g20070) and RAV1 (g9304) (Table S5). These genes represent targets upregulated, directly or indirectly, by *S-ELF3*.

## Discussion

Heterostylous self-incompatibility systems occur in many unrelated lineages, including *Primula*, *Turnera*, *Linum* and *Fagopyrum* (Li *et al*., 2016; Henning *et al*., 2022; Gutiérrez-Valencia *et al*., 2022). The structure of the genomic region that determines it, the S-locus, is similar in its general organization – it is a repeat-rich non-recombining region several megabases long. However the emergence of S-locus was independent in these lineages and genes recruited in the S-locus are different. For example, in *Primula forbesii*, GLO2 promotes cell expansion below the anther insertion point and thereby affects anther height (Huu *et al*., 2020b). In *Turnera*, the S-linked YUC6 gene influences pollen size and male mating type (Henning *et al*., 2022).

Despite the strict genetic control of heterostyly, homostylous (and usually self-compatible) forms occur in virtually all species where heterostyly is known. Homostyly can facilitate autonomous pollen transfer, while self-compatibility allows pollen to achieve fertilization. Together, these traits can provide reproductive assurance when pollinators and/or compatible mates are scarce. In natural populations of *Primula vulgaris*, homostyle plants produced more seeds than heterostylous plants in some populations and seasons, with variation in pollinator service contributing to this advantage (Piper *et al*., 1986). Genetic studies in *Linum* likewise document a transition from distyly to self-compatible homostyly through changes affecting the S-locus system (Gutiérrez-Valencia *et al*., 2024). Such transitions can be favoured when outcrossing is limited, though their recurrence does not establish a universal selective advantage. These studies provide a context for investigating the different genetic routes to homostyly in buckwheat.

Long homostyly is widely represented in buckwheat genetic resources. Several accessions have been described in the literature and been investigated through crossing, expression and genomic studies. Examples include the *F. homotropicum*-derived line KSC2, the breeding line Norin-PL1 and its derivative Kyukei SC7, as well as induced long-homostylous mutants (Matsui *et al*., 2003; Takeshima *et al*., 2019; Fawcett *et al*., 2023). In these flowers, the long pistil typical for LS plants occurs together with the long stamens typical for SS plants, bringing the reproductive organs to similar heights. Crossing experiments with KSC2 showed that self-compatible plants can retain directional compatibility relationships with the ancestral floral morphs. KSC2 pollen was accepted by pin but rejected by thrum stigmas, whereas KSC2 stigmas rejected pin but accepted thrum pollen (Matsui *et al*., 2003). Thus, self-compatibility can arise through a new combination of reproductive components while retaining aspects of the original heteromorphic system.

At the molecular level, disruption of S-ELF3 has been associated with the transition to long homostyly, and genome-based analysis linked this change to style elongation and altered female compatibility (Yasui *et al*., 2012; Fawcett *et al*., 2023). More recently, targeted CRISPR/Cas9 inactivation of FeS-ELF3 produced a self-compatible long-homostylous line in the cultivar Panda (Pinski *et al*., 2026). These results establish the loss of S-ELF3 activity as a way by which the short-pistil component of the SS phenotype can be changed. They also provide a useful comparison for short-homostylous plants, in which the short pistil is retained and the anthers are short, which is a characteristic of LS flowers. The two forms of homostyly therefore offer complementary ways to investigate how the components of heterostyly locus can be modified. In contrast to LS-homostyly, SS-homostyly in buckwheat remains poorly characterized at the genetic level, with published genetic and expression studies largely restricted to Pennline 10 and material derived from it. In Pennline 10, crossing analyses supported an s-type background and the contribution of multiple genes outside the S supergene to reduced style length (Marshall, 1969; Fesenko, 1989; MATSUI *et al*., 2004). The later study of gene expression in LS, SS and different types of homostyle flowers used the short-homostylous line L21SH, an F7 descendant of Botansoba × Pennline 10 (Takeshima *et al*., 2019). The available evidence therefore leaves substantial gaps in our understanding of how short homostyly develops and how it is coupled to self-compatibility.

A distinctive feature of KK5 and KK8 is the retention of an intact and transcriptionally active S-ELF3 gene, congruent with its established activity in short-style development. This is in contrast with long homostyly involving disruption or inactivation of S-ELF3 (Fawcett *et al*., 2023; Pinski *et al*., 2026) and with the case of Pennline10, which is a pin-type plant and thus does not carry either S-ELF3 or other genes of S-locus. In KK8 and KK5, S-ELF3 occurs in an unusual position within an approximately 700-kb segment on chromosome 1. In the canonical position of S-locus, on chromosome 2, KK8/5 plants have the same genome structure as LS plants. Thus the retention of S-ELF3 outside the native S-locus region and the absence of other components of S-locus offer an explanation for the persistence of an SS-type short pistil together with LS-type stamens. We propose that the S-ELF3-containing insertion on chromosome 1 originated through duplication of an approximately 700-kb segment from the S-locus region on chromosome 2 (Fig. 4). In this model, the ancestral SS plant carried an intact hemizygous S locus on chromosome 2 and lacked the insertion on chromosome 1 (Fig. 4.1). Duplication and insertion generated a “pre-HS” genotype that retained the native S-locus region and also carried the ectopic S-ELF3-containing segment. Such plants retain an SS phenotype (Fig. 4.2). Crossing of pre-HS with an LS plant produced a progeny where the ectopic S-locus segment on chromosome 1 segregated independently with the native S-locus region on chromosome 2 (Fig. 4.3). As a result, one quarter of the F1 progeny had the ectopic S-locus segment but lacked the native S-locus region on chromosome 2 (the genotype ss on chromosome 2 and S-ELF3 on chromosome 1). (Fig. 4.4). Such plants have HS phenotype. Subsequent self-pollination could generate descendants homozygous for the chromosome 1 insertion and thereby fix the short-homostylous genotype (Fig. 4.5). This model, reconstructed from the present genomic organization, explains how a short-pistil component could be retained on an otherwise LS-like S-locus background.

**Fig. 4.**
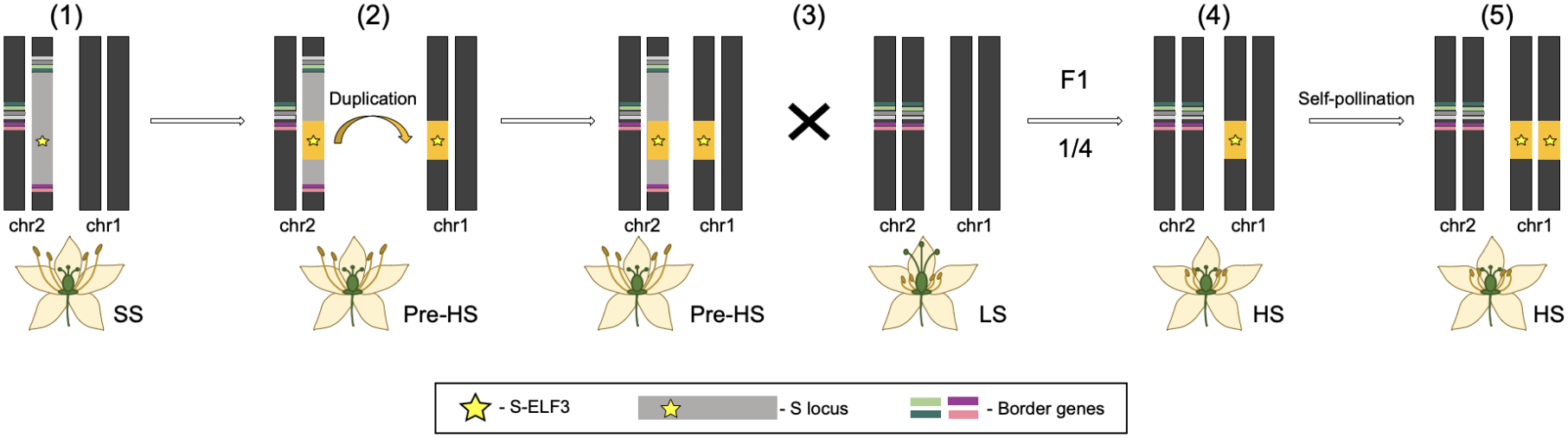
Proposed model of the origin of short-homostylous (HS) mutants. (1) An ancestral SS plant carries an intact hemizygous S locus, including functional S-ELF3, on chromosome 2 and lacks the insertion on chromosome 1. (2) Duplication and insertion of an approximately 700-kb S-ELF3-containing segment onto chromosome 1 generates a pre-HS plant retaining the native S locus and an SS phenotype. (3) The pre-HS plant is crossed with an LS plant lacking both the native S-associated region and the ectopic insertion. (4) HS progeny inherit the chromosome 1 insertion without the native S-associated region; this class accounts for one quarter of the F1 progeny. The corresponding Mendelian expectation assumes heterozygosity of the insertion in the pre-HS parent and independent segregation of the two regions. (5) Self-pollination can produce descendants homozygous for the insertion, allowing its subsequent fixation. Panels (1)–(5) depict the proposed ancestral events.

The S-locus is generally regarded as a structurally stable, recombinationally suppressed region that is inherited as an indivisible unit. The organization found in KK5 and KK8 argues against strict structural invariance. Indeed, the hemizygous architecture restricts ordinary allelic recombination across the morph-specific region, but does not prevent duplication or relocation of its components. Moreover, repetitive DNA may contribute to structural flexibility. The buckwheat S-locus associated region is rich in transposable elements, including Ty3-gypsy elements (Yasui *et al*., 2012), and plant retrotransposons are known to promote rearrangements through unequal homologous and illegitimate recombination (Devos *et al*., 2002; Ma *et al*., 2004). A repeat-rich context could therefore facilitate ectopic exchange or repair-associated rearrangements. An independent example of S-locus flexibility comes from the genome of *F. homotropicum*, in which S-locus is found on a chromosome homologous to chromosome 4 of *F. esculentum*, not on chromosome 2 (Fesenko *et al*., 2006; Fesenko & Fesenko, 2015; Zhang *et al*., 2023a), presumably due to the translocation in an ancestor of *F. homotropicum*. The relocation of an individual S-locus component that we found in KK5 and KK8, indicates that the S-locus also can be restructured by rearrangements that move or duplicate its parts. We expect that upon the expansion of our knowledge on buckwheat genetic resources (in particular, characterization of other homostylous lines) will reveal further modifications of the S-locus, indicating that its structural stability is relative and that its reorganization can contribute to reproductive variation.

The floral morphology of KK5 and KK8 and the structure of their genomes provides a biological rationale for interpreting their transcriptomes compared to typical morphs. Because their stamens resemble those of LS plants, genes showing LS-like expression are candidates for involvement in the developmental processes that produce LS-type stamens. Conversely, genes showing SS-like expression may include components contributing to the formation and maintenance of an SS-type short pistil. We therefore interpret these profiles as potentially reflecting different parts of the genetic network that controls floral phenotype. The strongest functional signal comes from actin-associated enrichment in LS-like components. Differences in cytoskeletal organization contribute to differences in cell division and elongation. Cell elongation is a major mechanism responsible for the difference in length of floral parts in LS and SS morphs of Primula and Turnera (Shore *et al*., 2019b; Huu *et al*., 2020c; Liu *et al*., 2024). Our results suggest that the same is true for buckwheat. Another notable fraction of LS-like genes is related to pollen development and maturation. In particular, ones encoding enzymes involved in cell wall reorganization like g23093 - homolog of polygalacturonase QUARTET 3 (QRT3) which is required for degradation of the pollen mother cell wall during microspore separation (Rhee *et al*., 2003b; Mecchia *et al*., 2017). A gene g24049, which encodes GLOX1-like protein also showed LS-like downregulation. In Arabidopsis its homolog is a direct target of MYB80 expressed during tapetal and pollen development (Phan *et al*., 2011). Interesting, that LS-like genes include two homologs of S-locus genes in Turnera – YUC6 encoding indole-3-pyruvate monooxygenase and SPH1 which encodes secreted peptide with yet unknown function. These genes, together with the third S-locus gene, BAHD, are present exclusively in SS plants (Shore *et al*., 2019b). BAHD is responsible for female incompatibility and development of short style (being thus a functional analog of S-ELF3 in buckwheat) while YUC6 and SPH1 are responsible for anther length, pollen size and male incompatibility (Henning *et al*., 2020a, 2022). In buckwheat the homologs of these genes lie outside the S-locus (YUC6 homolog, g3993 – at 9.4 Mb of chromosome 2, SPH1 homolog, g20259 – at 104.5 Mb of chromosome 6) but are downregulated in LS (and short homostyle) plants. This suggests that though the genes of the S-locus in these two distylous taxa are different, the underlying genetic mechanism leading to phenotypes is at least partially conserved.

The SS-like component provides insights into the structure of the genetic network controlled by S-ELF3 – because this is the only gene of S-locus that is present in both SS and KK8/5. SS-like upregulated genes included the homolog of DRM1 gene (g20070) which encodes an auxin-repressive protein whose expression is marker of growth arrest and bud dormancy. It is now unclear whether the growth arrest is the consequence or a cause of DRM1 expression but at least this association seems to be conserved within flowering plants (for review see Rae *et al*., 2013). Another indicator of growth arrest is the expression of homolog of RAV1. In A. thaliana RAV1 encodes a transcription factor with AP2/ERF and B3 DNA-binding domains which negatively regulates plant growth (Hu *et al*., 2004; Mandal *et al*., 2023). Its transcription is downregulated by brassinosteroids; its overexpression in SS and short homostyle plants aligned well with the model proposed by Henning *et al*., (2020b) which implies that SS flowers have relatively low brassinosteroid and high auxin concentration. Earlier the gene encoding polygalacturonase was found to be expressed preferentially in short styles despite being unlinked to the S locus (Takeshima *et al*., 2019). Our data are congruent with their conclusion that this gene is regulated by S-ELF as we observe the increased expression of the same gene (g18465) in SS-like fraction of DE genes. This pattern has also paralleled other distylous plants, in particular, *Turnera* (Athanasiou *et al*., 2003).

Our results show how the rearrangement within S-locus can lead to new floral phenotypes, namely short style homostyly. We propose a model how this rearrangement can have emerged and be captured. Accessions characterized here provide material for resolving how the S-locus system and its downstream genes coordinate floral morphology and compatibility, and how changes in this coordination can enable self-fertilization.

## Methods

### Plant material

The study focused on two homostylous forms KK5 and KK8 with short pistils and stamens, i.e. short homostyles. KK5 was isolated at the Federal Research Center “Nemchinovka” (Moscow Region) within material originating from Tatarstan Institute of Agriculture (Kazan) and was previously described as a form with single-locus-controlled homostyly (Zakharov, 1980). KK8 was found at the Federal Scientific Center of Legumes and Groat Crops in a sample of the cultivar ‘Bogatyr’ taken from a commercial field in the Orel Region, Russia. Seeds of *F. esculentum* ssp. *ancestrale*, as well as of *F. homotropicum* C9139 and of *thl* mutant were obtained from Prof. O. Ohnishi. For crossing experiments of KK8 and KK5 with heterostyle buckwheat we used long-style (pin-morph) and short-style (thrum-morph) plants of the cultivar “Dozhdik”. For crossing experiments with long-homostyle plants we used accessions HL1 and HL3. HL1 was isolated at the Krasnoyarsk Institute of Agriculture, Krasnoyarsk Region, Russia (Zamyatkin, 1971). HL3 was isolated at the Federal Scientific Center of Legumes and Groat Crops, Orel Region. For transcriptomic experiments we used Shinano1 cultivar as a source of long-style and short-style samples.

### DNA extraction for long-read sequencing

Leaf tissue (1 g) was ground in liquid nitrogen and lysed for 24 h in 25 mL of extraction buffer (100 mM Tris, 1.4 M NaCl, 20 mM EDTA, 2% [w/v] CTAB, 1% [w/v] PVP, 1% [w/v] Na₂SO₃, and 1% [v/v] β-mercaptoethanol) at room temperature with gentle rotation (3–5 rpm). Throughout DNA isolation, vortexing was omitted, and all liquid transfers were performed using Pasteur pipettes or wide-bore pipette tips to minimize mechanical shearing. The lysate was deproteinized twice with an equal volume of chloroform (1:1, v/v) for 12 h per step under the same rotation conditions, followed by centrifugation at 3,000 × g for 15 min. DNA was precipitated with two-thirds volume of isopropanol, pelleted by centrifugation at 3,000 × g for 15 min at 20 °C, washed with 70% (v/v) ethanol, air-dried, and allowed to dissolve in 1 mL of nuclease-free water for 12 h.

For size selection, the DNA solution was incubated at 65 °C for 15 min, immediately mixed with 0.3× (v/v) AMPure XP beads (Beckman Coulter) on a rotator (5–7 rpm for 3–5 min), washed twice with 70% (v/v) ethanol on a magnetic rack, and eluted in 60 µL of nuclease-free water at 65 °C for 15 min. A second round of size selection was performed using the Short Read Eliminator (SRE) XL Kit (PacBio).

The sequencing library was prepared using the Ligation Sequencing Kit SQK-LSK114 (Oxford Nanopore Technologies) in conjunction with the NEBNext Companion Module (New England Biolabs). End-repair and dA-tailing were performed at 20 °C for 30 min followed by 65 °C for 20 min, after which the DNA was purified with 1× AMPure XP beads and eluted in nuclease-free water at 65 °C for 15 min. Adapter ligation was carried out at 20 °C for 60 min. The resulting library was purified with 0.3× AMPure XP beads using two 5–7 min washes on a rotator and eluted in 60 µL of Elution Buffer at 37 °C for 30 min. Sequencing was performed on R10.4.1 flow cells loaded with ∼300 ng of library using wide-bore pipette tips, with intermediate flow cell washes and library reloads.

### RNA extraction, library preparation and sequencing

Plant material was taken from plants grown in a growth room at 22-23C under 16/8 light-dark photoperiod. RNA was extracted using RNEasy plant mini kit (Qiagen) with the addition of Plant RNA Isolation Aid reagent (Ambion) into lysis buffer. RNA libraries were prepared using NEBNext Ultra II sample preparation kit (New England Biolabs, USA) and sequenced on HiSeq4000 (Illumina, USA) platform in single read mode with read length 150 bp.

### Pore-C library preparation

Plant leaf tissue (2–3 g) was cross-linked in 2% formaldehyde in nuclei isolation buffer (20 mM MES pH 8.0, 250 mM sucrose, 1 mM MgCl₂, 5 mM KCl, 40% glycerol, 0.25% Triton X-100, 0.1 mM PMSF, 0.1% β-mercaptoethanol) under vacuum (160 mbar, 1 h) and quenched with 0.2 M glycine. Tissue was ground in liquid nitrogen, resuspended in a formaldehyde-free buffer, filtered through a 50 µm mesh, and centrifuged at 2,800 × g (15 min, 4 °C). Nuclei were washed in a 1.5 M sucrose buffer (NIB with 1.5M sucrose) and purified through a 1.7 M sucrose cushion (NIB with 1.7M sucrose) at 16,000 × g (40 min, 4 °C). Then they were resuspended in 1.5 M sucrose buffer, centrifuged at 1900 g for 5 minutes at +4°C and resuspended in restriction enzyme buffer (1 M NaCl, 500 mM Tris-HCl, 100 mM MgCl₂, 10 mM DTT). After permeabilization with 0.5% SDS (62 °C, 15 min) and quenching with Triton X-100, chromatin was digested overnight at 37 °C with Kzo9I (SibEnzyme) and heat-inactivated (65 °C, 20 min). Proximity ligation was performed with T4 DNA ligase (NEB; 16 °C, 6–8 h), followed by overnight reverse cross-linking with Proteinase K and SDS at 56 °C. Extracted DNA was sequenced on an Oxford Nanopore Technologies platform according to the manufacturer’s protocol.

### HiC library preparation

For HiC, fixation and isolation of nuclei was performed as described above. The HiC protocol was performed using the EpiTect Hi-C kit (Qiagen). Hi-C libraries were sequenced on Nextseq instruments (Illumina) with 150+150 read length.

### Pollen germination

Pollen tubes observation was done as described previously (Fesenko, Fesenko, 2011)

### Genome assembly KK8

Oxford Nanopore Technologies (ONT) reads were basecalled with Guppy 4.6.4 (https://nanoporetech.com/document/Guppy-protocol) using the dna_r9.4.1_e8.1_sup model. Quality filtering was disabled during basecalling to maximise read yield. ONT adapters were trimmed with Porechop 0.2.4 (https://github.com/rrwick/Porechop). Shotgun Illumina and Hi-C Illumina reads were trimmed with fastp 0.23.2 (Chen et al., 2018).

Contigs were assembled with NextDenovo 2.5.2 (Hu *et al*., 2024), with the minimum read overlap increased to 2000 bp to reduce the size of intermediate PAF files and accelerate the assembly. Contigs were polished with HyPo 1.0.3 (Kundu *et al*., 2019) using both ONT and Illumina reads. Scaffolding was performed with YaHS 1.2a.2 (Zhou *et al*., 2023) using Hi-C reads. Scaffolds were additionally polished with NextPolish 1.4.1 (Hu et al., 2020) using ONT and Illumina reads. The contact map produced by YaHS was visualised in Juicebox 1.9.8 (Durand *et al*., 2016); scaffolding errors observed in Juicebox were corrected with a custom Python script. This yielded eight chromosomal scaffolds, along with numerous short scaffolds and contigs. The latter represented fragments of the nuclear genome that did not assemble into the eight chromosomal scaffolds, as well as the mitochondrial genome, the plastid genome, and genomes of contaminants or symbionts.

### SS-Fea

ONT reads were basecalled with Dorado 0.7.0 (https://github.com/nanoporetech/dorado) using the dna_r10.4.1_e8.2_400bps_sup@v5.0.0 model. Quality filtering was disabled to maximise read yield, and adapters were trimmed with Dorado 0.7.0. ONT reads were corrected with HERRO (Stanojević *et al*., 2026), implemented in Dorado 0.7.1. Shotgun Illumina and Hi-C Illumina reads were trimmed with fastp 0.23.4 (Chen *et al*., 2018).

Contigs were assembled with Mabs-hifiasm from Mabs 2.28 (Cheng *et al*., 2021; Schelkunov, 2023), using eudicots_odb10.2020-09-10 as the reference protein dataset. Contigs were polished with NextPolish 1.4.1 (Hu *et al*., 2020) using ONT and Illumina reads. Uncorrected ONT reads were used for polishing to avoid the potential influence of overcorrections introduced during HERRO correction.

The BUSCO gene coverage distribution generated with calculate_AG from Mabs 2.28, using eudicots_odb10.2020-09-10, suggested the presence of haplotypic duplications. These duplications were reduced with purge_dups 1.2.6 (Guan *et al*., 2020), without providing coverage or cutoff files (https://github.com/dfguan/purge_dups/issues/112).

Scaffolding was performed with YaHS 1.2a.2 (Zhou *et al*., 2023) using Hi-C reads. The resulting contact map was visualised in Juicebox 1.9.8 (Durand *et al*., 2016), and scaffolding errors identified during inspection were corrected with a custom Python script. This produced eight chromosomal scaffolds and additional short scaffolds and contigs, which were screened as described.

### KK5

ONT long reads were basecalled with Dorado 1.2.0 using the dna_r10.4.1_e8.2_400bps_sup@v5.2.0 model and the --emit-moves option, which adds a move table to the BAM file. Adapter trimming and filtering of reads with a mean Phred quality below 7 were performed with the same tool.

Contigs were assembled with Hifiasm 0.25.0-r726 (Cheng *et al*., 2021) using the options -D 50 -N 1000. The resulting draft assembly was polished with Dorado in the mode that uses the move table information. Scaffolding was performed manually: arms of chromosomes that had split were joined in the orientation inferred from the Fea SS reference, with 100 Ns placed between the joined fragments. Assembly structure was evaluated using Pore-C contact maps. ONT Pore-C chromatin conformation capture data were analysed with the wf-pore-c workflow (v1.3.1, RRID:SCR_027517; https://github.com/epi2me-labs/wf-pore-c) implemented in Nextflow 25.10.2 with the options --cutter DpnII --hi_c --paired_end --paired_end_maximum_distance 200 --paired_end_minimum_distance 100 --chunk_size 100000 -profile singularity. The resulting contact map was visualised in Juicebox.

#### Removal of organellar and contaminant sequences

For each of the three assemblies, small scaffolds and contigs (i.e. all except the chromosomal scaffolds) were screened for organellar and contaminant sequences. Plastid and mitochondrial sequences were identified by aligning the small scaffolds and contigs with BLASTn 2.11.0 (Camacho *et al*., 2009) against the plastid chromosome of *Fagopyrum esculentum* cultivar Dasha (NCBI accession MT364821.1) and all ten mitochondrial chromosomes of the same cultivar (NCBI accessions MT318702.1, MT318703.1, MT318705.1, MT318701.1, MT318704.1, MT318706.1, MT318708.1, MT318709.1, MT318710.1, MT318707.1), using an E-value threshold of 0.001 and retaining all matches. Scaffolds and contigs with more than 50 % of their length covered by matches were considered plastid or mitochondrial and removed. This resulted in the removal of eight sequences with a total length of 1,107,279 bp from KK8, 52 contigs from KK5 with a total length of 6,736,731 bp, six sequences with a total length of 688,987 bp from Fea SS.

Contamination and symbiont sequences were identified by aligning the same set of small scaffolds and contigs with Megablast 2.11.0 (Camacho *et al*., 2009) with an E-value threshold of 0.001 against the NCBI nt database (Sayers *et al*., 2021) as of 2023-04-09, retaining the five best matches per query. If more than half of the five best matches belonged to organisms outside Embryophyta, the sequence was considered to be of contaminant or symbiont origin. No such sequences were found in KK8 or KK5; six bacterial sequences with a total length of 338,551 bp were removed from Fea SS.

#### Genome assembly quality control

Assembly statistics (N50, total size, numbers of contigs and scaffolds) were calculated with SeqKit 2.5.0 (Shen *et al*., 2024). Gene assembly completeness was assessed with BUSCO 5.4.6 for KK8 and KK5 and BUSCO 5.7.0 for Fea SS (Manni *et al*., 2021) using the eudicots_odb10.2020-09-10 and viridiplantae_odb10.2020-09-10 datasets. The extent of haplotypic duplication was estimated by visualising the coverage distribution of BUSCO genes with the calculate_AG tool from Mabs 2.19 (KK8), 2.30 (KK5), or 2.28 (Fea SS) (Schelkunov, 2023) using the eudicots_odb10.2020-09-10 dataset.

#### Chromosome numbering and orientation

Chromosomes in KK8 were numbered and oriented by homology to the chromosomes of *Fagopyrum tataricum* cv. Pinku1 (“HERA assembly”; Du & Liang, 2019). The same numbering is used in previous studies (He *et al*., 2023; Gunko *et al*., 2025). Chromosomes in KK5 were numbered and oriented relative to KK8. For these comparisons, homology was established by identifying BUSCO genes with BUSCO 5.4.6 and the eudicots_odb10.2020-09-10 dataset, and by constructing a Circos 0.69 diagram (Krzywinski *et al*., 2009) with arcs connecting single-copy genes belonging to the same orthogroup.

The chromosomes of Fea SS were numbered and oriented relative to the *F. esculentum* line KK8. Nuclear scaffolds of the two assemblies were aligned with Minimap2 2.28 (Li, 2018) using -x asm20. Homology was visualised with Circos 0.69 using alignments at least 150,000 bp long. Chromosomal scaffolds were then renamed and reoriented with custom scripts.

### Structural genome annotation

The KK8, KK5, and Fea SS genomes were annotated with the same pipeline. Before annotation, repetitive sequences were masked with RepeatModeler 2.0.5 (options -engine rmblast -LTRStruct) and RepeatMasker 4.1.6 (options -engine rmblast -xsmall -nolow -gff); simple repeats were then unmasked (Flynn *et al*., 2020; https://www.repeatmasker.org).

Annotation was performed with the BRAKER v3.0.8 pipeline (Gabriel *et al*., 2024) using RNA-Seq mapping data and the OrthoDB Viridiplantae protein database (Tegenfeldt *et al*., 2025). Published RNA-Seq data of *Fagopyrum esculentum* were obtained from NCBI SRA (study SRP158912, Illumina HiSeq 2000), and newly generated RNA-Seq data were obtained from PRJEB132111. Quality trimming and adapter removal were performed with fastp 0.20.1 (Chen *et al*., 2018).

RNA-Seq reads were mapped with STAR 2.7.11a using the --outSAMstrandField intronMotif option (Dobin *et al*., 2013). To reduce the misalignment of reads of organellar origin to the nuclear genome, plastid and mitochondrial sequences were added to the mapping reference, namely the plastid chromosome of *F. esculentum* cultivar Dasha (NCBI accession MT364821.1) and all ten mitochondrial chromosomes of the same cultivar (NCBI accessions MT318702.1, MT318703.1, MT318705.1, MT318701.1, MT318704.1, MT318706.1, MT318708.1, MT318709.1, MT318710.1, MT318707.1).

From the resulting annotation, the longest protein-coding isoform was selected for each gene, plastid and mitochondrial genes were removed, and genes encoding proteins shorter than 33 amino acids were discarded. The quality of the structural annotation was assessed with BUSCO in protein mode using the Viridiplantae (viridiplantae_odb10) and Eudicots (eudicots_odb10) datasets.

### Functional genome annotation

Genes from the structural annotation for Fea genome were functionally characterised with two tools.

Protein sequences were searched against the NCBI non-redundant protein database (as of 2024-03-27) with DIAMOND v2.1.16 (Buchfink et al., 2015), using an E-value threshold of 1 × 10⁻⁵ and retaining only the single best hit per query.

In addition, functional annotation was performed with the PANNZER2 web service (http://ekhidna2.biocenter.helsinki.fi/sans/) using the ARGOT predictor (Törönen et al., 2018). Only sequences satisfying the following thresholds were retained: query coverage (qcov) ≥ 0.6, subject coverage (scov) ≥ 0.6, minimum alignment length ≥ 30 amino acids, and sequence identity between 40 % and 100 %. GO terms associated with each sequence were retrieved and then expanded along the Gene Ontology hierarchy to obtain the full set of annotations, including parent terms. The entire workflow (FASTA preparation, query submission, parsing of HTML output, and GO term propagation) was automated with a custom Python 3 script. The results of both tools were merged into a single table with a custom script.

### Transcriptome data and differential expression analysis

RNA-Seq data (PRJEB132111) were mapped with STAR 2.7.11a using the options --sjdbGTFfeatureExon exon --sjdbGTFtagExonParentTranscript transcript_id --sjdbGTFtagExonParentGene gene_id --quantMode GeneCounts against the Fea SS reference with the annotation described above. For each gene, reads from both strands were counted together. Two biological replicates were used for each sample.

Differential expression was analysed with DESeq2 1.50.2 (Love *et al*., 2014) in R 4.5.1. Genes were considered differentially expressed if padj < 0.05 and |log2FoldChange| > 1. Inflorescences and flowers were analysed separately. Pairwise comparisons comprised LS versus SS, KK8 versus SS, and KK8 versus LS in both organs; KK5 versus SS and KK5 versus LS were analysed for inflorescences only. In the LS versus SS comparison, SS served as the background; in comparisons involving the HS lines, SS and LS served as the background, respectively. For expression profiling of selected genes, read counts from inflorescence and flower samples were jointly normalized using DESeq2 size factors. Normalized counts were then averaged across the two biological replicates for each genotype and organ. Mean normalized expression values were rounded to two decimal places and visualized as a heatmap.

Directional overlap profiles were defined using genes that were differentially expressed in both relevant comparisons. LS-like upregulated and downregulated sets contained genes showing the same direction of change in the mutant versus SS and in LS versus SS. SS-like upregulated sets contained genes upregulated in the mutant versus LS and downregulated in LS versus SS; SS-like downregulated sets contained the opposite combination (downregulated in the mutant versus LS and upregulated in LS versus SS). Thus, for LS-like profiles, upregulation and downregulation are defined relative to the mutant versus SS, whereas for SS-like profiles they are defined relative to the mutant versus LS. These categories describe correspondence in the direction of change, not equality of expression levels, and can overlap. The intersections between the corresponding KK5 and KK8 profiles were analysed separately.

GO enrichment analysis was performed separately for upregulated and downregulated gene sets and for the selected LS-like, SS-like, and shared profiles using GOATOOLS 1.4.12 (Klopfenstein *et al*., 2018). The find_enrichment.py script was run with -pval=0.05 --method=fdr_bh --pval_field=fdr_bh; P-values were adjusted using the Benjamini–Hochberg procedure. GO annotations were based on the GO release 2026-07-26. Terms with an adjusted P-value < 0.05 and a higher proportion of annotated genes in the test set than in the background were interpreted as overrepresented. Underrepresented terms (marked as “p”, i.e., purified, in the GOATOOLS output) were filtered out from the final result. The reported enrichment tables used a background of all 28,703 annotated genes.

GO terms were clustered with GOMCL v.0.0.1 (Wang *et al*., 2020b) using go-basic.obo and GOATOOLS-format input (-got GOATOOLS). Biological process, cellular component, and molecular function terms were included (-gotype BP CC MF), and only GO terms smaller than 1,000 genes were retained (-gosize 1000). Heatmaps (-hm), similarity-based networks (-nw), GO hierarchy graphs and tabular hierarchy outputs (-hg -hgt), similarity-score distributions (-ssd), and GO-term depth information (-d) were also requested.

### S-locus structure and gene collinearity analysis

The S-locus region on chromosome 2 and homologous sequences were compared in SS-Fea, KK8, and KK5 and previously published assemblies of S- and s-haplotypes. Scaffolds 21180 and 2156 from the *F. esculentum* GS1 assembly reported by Fawcett et al., **(2023)** (GCA_033239085.1) were used as the s- and S-haplotype references, correspondingly. Also, an assembly Tuka_h2 from Hess et al. 2026a, corresponding to LS plant, was used to get additional data on the genomic structure of s-haplotype. Gene sequences from the SS-Fea chromosome 2 region were aligned with BLASTn 2.12.0 to identify homologous regions and corresponding coordinates. Orthology relationships between genes of the different lines were inferred with OrthoFinder 2.5.4 **(Emms & Kelly, 2015, 2019)** with default parameters.

### Genome-wide SNP divergence analysis

To assess genome-wide genetic divergence between KK5 and KK8, Oxford Nanopore long reads from KK5 were mapped to the KK8 genome assembly using Minimap2 v. 2.30 (Li, 2018) with the lr:hq preset. The resulting alignments were converted to BAM format, sorted and indexed using SAMtools v. 1.15.1 (Danecek *et al*., 2021). Variant calling was performed using Clair3 v. 2.0.0 (Su *et al*., 2022) with the r1041_e82_400bps_sup_v520 model. Only SNPs passing the variant quality filter (FILTER = PASS) and carrying exclusively non-reference alleles (genotypes 1/1 or 1/2) were retained. Insertions and deletions were excluded, whereas multiallelic SNPs meeting these criteria were retained. Per-base read depth was calculated using SAMtools depth, and regions with zero read coverage were identified. SNP divergence was calculated across all eight chromosomes using 2-Mb sliding windows with a step size of 400 kb. For each window, divergence was expressed as the percentage of unique SNP positions relative to the number of nucleotide positions with non-zero read coverage. Windows with no read coverage were assigned a value of zero. SNP divergence values were plotted at the midpoint of each window, and mean divergence for each chromosome was calculated as the arithmetic mean of the window-specific divergence values (Fig. S7).

### Comparative sequence analysis of the *S*-locus insertion region

To refine the boundaries of the *S*-locus insertion in KK8 and KK5, the genomic region between the border genes on chromosome 1 was compared with the corresponding regions of published *Fagopyrum esculentum* genome assemblies, including SS-Fea, Pintian4, and both haplotypes of the hybrid cultivar Tuka (He *et al*., 2023; Hess *et al*., 2026a,b). The *S*-locus region on chromosome 2 of SS-Fea was additionally included in the comparison. Pairwise nucleotide sequence alignments were generated using BLASTN v. 2.12.0+ (Camacho *et al*., 2009) and visualized as dot plots using Dotplotic v. 1.0.0 (Miyazawa & Oda, 2025). Only alignments with a sequence identity of ≥ 95% were retained for visualization, with colour indicating the percentage of sequence identity (Fig. S6).

### Genome visualisation

Genomes were compared with Minimap2 2.30. The distribution of repeats, whole-genome alignments, and structural rearrangements between genomes were visualised with Circos 0.69-10 (Krzywinski *et al*., 2009).

## Acknowledgements

This study was supported by Ministry of science and higher education, project #075-15-2025-476

## Author contributions

SRP performed major part of computational analysis, developed figures, contributed to experiments and drafted the manuscript, NNF and INF performed crossing and pollen germination experiments, MIS contributed to computational analysis, MAE, AVK, AAP, MDL contributed to experiments, AAP and MDL conceived and coordinated the study and revised the manuscript. All authors have read and approved the manuscript.

## Data availability

Raw sequencing reads, genome assemblies, and annotation files have been deposited in deposited in the European Nucleotide Archive (ENA) under BioProjects PRJEB132111 (RNA-seq), PRJEB131994 (KK5 genome assembly, annotation and Pore-C reads), PRJEB132122 (SS-Fea genome assembly, annotation and Hi-C reads) and PRJEB132123 (KK8 Hi-C reads). The KK8 assembly was previously published (Gunko et al. 2025) and is available under accession number GCA_965199375.1, with its structural annotation under accession number ERZ25067739.

## Supporting Information

**Table S1** Summary of Oxford Nanopore sequencing read statistics for *Fagopyrum esculentum* accessions. Sequencing platforms, chemistry versions, total throughput, and read length metrics across the three studied morphs/lines (Fea, KK8, and KK5).

**Table S2** Genomic coordinates of orthologous genes across the insertion border region on chromosome 1 in KK8, KK5, and Fea (SS) corresponding to Fig. 3e.

**Table S3.** Differentially expressed genes (DEGs) across pairwise comparisons and set intersections in *Fagopyrum esculentum* identified by DESeq2 in inflorescences and flowers. **Table S4** Gene Ontology (GO) enrichment and GOMCL semantic clustering for upregulated and downregulated differentially expressed genes from pairwise comparisons in inflorescences and flowers, based on the DEG sets presented in Table S3.

**Table S5** Differentially expressed genes assigned to LS-like and SS-like expression profiles in homostylous lines KK8 and KK5.

**Table S6** Gene Ontology enrichment analysis of genes assigned to LS-like and SS-like expression profiles and their intersections in homostylous lines KK8 and KK5, based on the gene sets presented in Table S5.

**Figure S1** Circos plot of different genomic tracks for Fea.

**Figure S2** Genome-wide Hi-C contact maps for KK8, KK5, and Fea assemblies.

**Figure S3** Genomic coordinates and gene IDs of S-locus border and flanking genes across an extended set of *Fagopyrum esculentum* accessions.

**Figure S4** Pairwise whole-genome Circos alignments among *Fagopyrum esculentum* accessions Fea, KK8, and KK5.

**Figure S5** Circos plots of minimap2 alignments for line KK5 against SS-Fea and LS accessions.

**Figure S6** BLAST dot plots comparing the *S*-locus insertion region on chromosome 1 of KK8 with *Fagopyrum esculentum* accessions and haplotypes.

**Figure S7** SNP density across KK8 chromosomes based on KK5 reads in sliding windows.

**Figure S8** Read coverage across the translocated region and flanking sequences on chromosome 1 (29–34 Mb) in Fea (SS), KK8, and KK5.

**Figure S9** Mean normalized expression of *S*-locus, flanking, and border genes across flowers and inflorescences in LS, SS, KK8, and KK5.

**Figure S10** Proportional Venn diagrams showing overlaps of differentially expressed genes across tissues and homostylous lines in *Fagopyrum esculentum*.

**Figure S11** Venn diagrams illustrating the derivation of directional LS-like and SS-like differentially expressed gene profiles in inflorescences and flowers of the homostylous line KK8.

**Figure S12** Venn diagram illustrating the derivation of directional LS-like and SS-like differentially expressed gene profiles in inflorescences of the homostylous line KK5.

