## Supporting Information for "Relocation of a style-length determinant S-ELF3 from S-locus drives short-style homostyly and self-compatibility in common buckwheat"

**Fig. S1** Circos plot of different genomic tracks for Fea. Heatmaps show track density in 1-Mb bins ranging from lowest (dark blue) to highest (dark red): (1) GC content per chromosome; (2) gene density distribution; (3) *Gypsy* LTR retrotransposon distribution; (4) other LTR distribution; (5) non-LTR retrotransposon distribution; (6) DNA transposon distribution. The range for each track is indicated inside the plots.

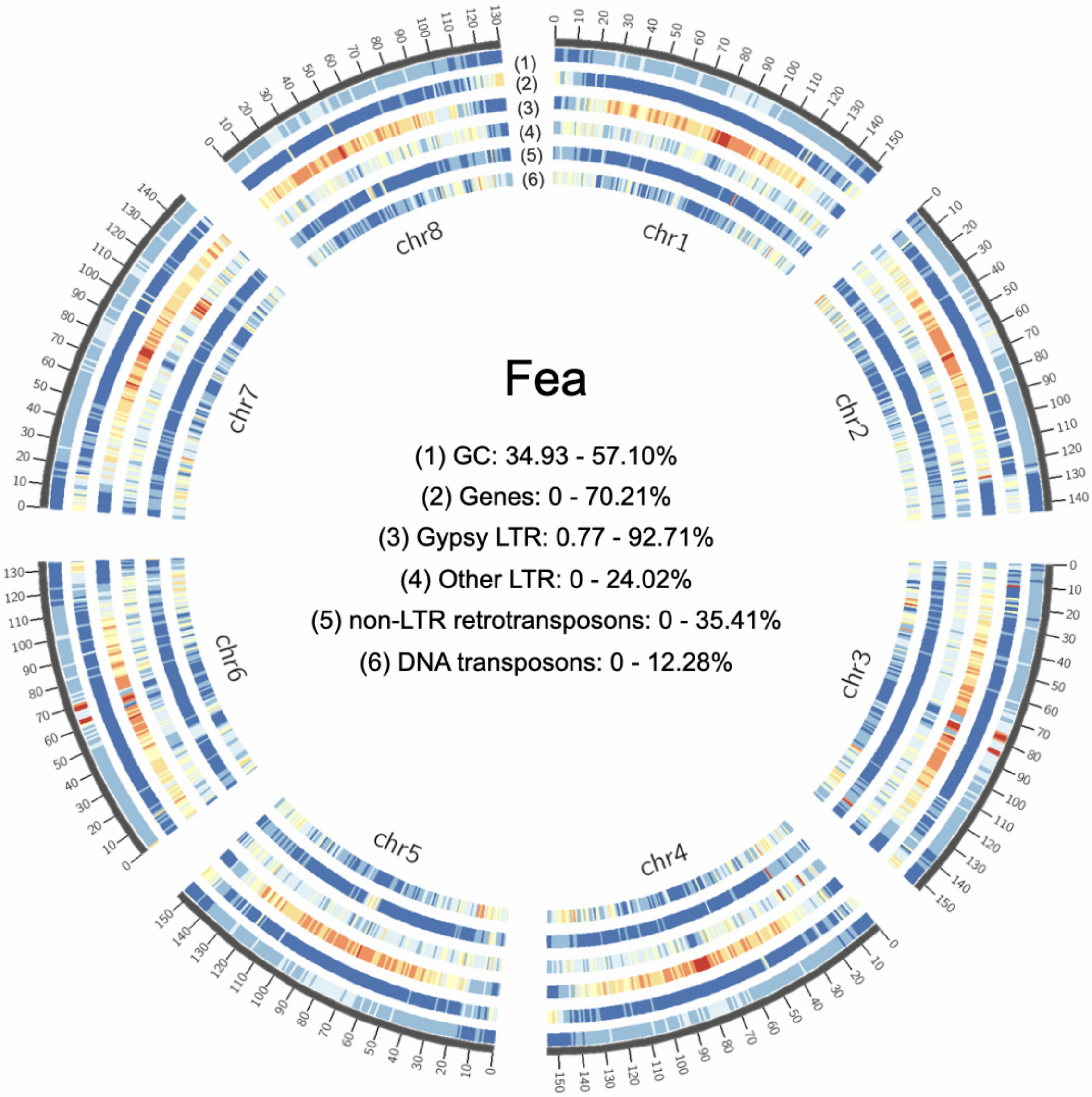

**Fig. S2** Genome-wide Hi-C contact maps for *Fagopyrum esculentum* assemblies KK8 **(a)**, KK5 **(b)**, and Fea **(c)**. Contact maps were visualized at 300-kb resolution using Juicebox. Color intensity corresponds to the number of Hi-C interaction counts between genomic bins. Color scale ranges were adjusted independently for each assembly to optimize contact pattern visualization; therefore, signal intensity is not directly comparable across panels.

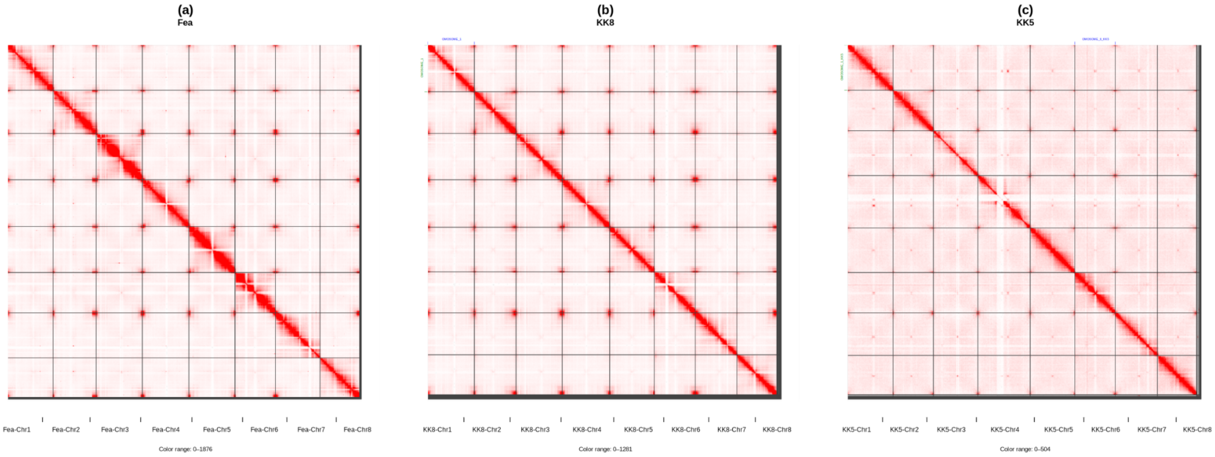


**Fig. S3** Genomic coordinates and gene IDs of *S*-locus border and flanking genes across an extended set of *Fagopyrum esculentum* accessions. Homologous sequences of the *S*-locus border and flanking genes, as well as *S-ELF3*, were identified using BLAST searches across genome assemblies representing SS, LS, and HS morphs. The comparison includes Fea (SS), the S- and s-scaffolds (scaffolds 2156 and 21180, respectively; Fawcett et al., 2023), the Tuka-h2 haplotype (LS; Hess et al., 2026), and the homostylous lines KK8 and KK5. Corresponding genes are indicated by the same color across assemblies. Dashes indicate the absence of *S-ELF3*. In KK8 and KK5, *S-ELF3* is located on chromosome 1, whereas the border and flanking genes are located on chromosome 2.

| | | | | | | | | |
|---|---|---|---|---|---|---|---|---|
| **Fea (SS)** | **Gene** | **Gene X (Fesc_anc_g4720)** | **Gene Y (Fesc_anc_g4721)** | **Border green (Fesc_anc_g4722)** | **Border aqua (Fesc_anc_g4724)** | **S-ELF3 (Fesc_anc_g4730)** | **Border purple (Fesc_anc_g4731)** | **Border pink (Fesc_anc_g4732)** |
| | Coordinate | Chr2: 54,870,856 – 54,880,528 | Chr2: 55,110,167 – 55,112,035 | Chr2:55,496,096 – 55,497,361 | Chr2:55,660,286 – 55,664,004 | Chr2:57,850,808 – 57,854,448 | Chr2:59,140,410 – 59,143,247 | Chr2:59,483,536 – 59,493,896 |
| **S-scaffold (scaffold 2156)** | **Gene** | **Gene X** | **Gene Y** | **Border green** | **Border aqua** | **S-ELF3** | **Border purple** | **Border pink** |
| | Coordinate | 6,082,487 – 6,092,166 | 6,322,016 – 6,323,884 | 6,454,886 – 6,456,154 | 6,681,692 – 6,685,148 | 8,252,051 – 8,256,001 | 9,177,172 – 9,180,009 | 9,354,504 – 9,364,881 |
| **s-scaffold (scaffold 21180)** | **Gene** | **Border aqua** | **Border green** | **Gene Y** | **Gene X** | **–** | **Border purple** | **Border pink** |
| | Coordinate | 4,530,915 – 4,527,191 | 4,726,756 – 4,725,491 | 4,861,080 – 4,862,948 | 4,964,550 – 4,975,330 | – | 5,372,426 – 5,369,589 | 5,493,932 – 5,504,318 |
| **Tuka-h2 (LS)** | **Gene** | **Border aqua** | **Border green** | **Gene Y** | **Gene X** | **–** | **Border purple** | **Border pink** |
| | Coordinate | CFWXIZ010000006.1: 54,142,968 – 54,144,951 | CFWXIZ010000006.1: 54,390,869 – 54,392,134 | CFWXIZ010000006.1: 54,737,075 – 54,735,207 | CFWXIZ010000006.1: 54,808,162 – 54,818,286 | – | CFWXIZ010000006.1: 55,542,056 – 55,544,893 | CFWXIZ010000006.1: 55,676,938 – 55,687,314 |
| **KK8 (HS)** | **Gene** | **Border aqua (Fesc_KK8_g4764)** | **Border green (Fesc_KK8_g4766)** | **Gene Y (Fesc_KK8_g4770)** | **Gene X (Fesc_KK8_g4771)** | **S-ELF3 (Fesc_KK8_g1295)** | **Border purple (Fesc_KK8_g4774)** | **Border pink (Fesc_KK8_g4775)** |
| | Coordinate | Chr2: 54,249,712 – 54,253,381 | chr2: 54,508,474 – 54,509,740 | Chr2: 54,864,430 – 54,866,298 | Chr2 54,937,386 – 54,947,490 | **Chr1:**31,481,494 – 31,485,447 | Chr2: 55,658,095 – 55,660,932 | Chr2: 55,804,408 – 55,814,783 |
| **KK5 (HS)** | **Gene** | **Border aqua (Fesc_KK5_g4649)** | **Border green (Fesc_KK5_g4651)** | **Gene Y (Fesc_KK5_g4652)** | **Gene X (Fesc_KK5_g4653)** | **S-ELF3 (Fesc_KK5_g1225)** | **Border purple (Fesc_KK5_g4655)** | **Border pink (Fesc_KK5_g4656)** |
| | Coordinate | Chr2: 54,673,526 – 54,677,195 | Chr2: 54,925,936 – 54,927,201 | Chr2: 55,270,303 – 55,272,171 | Chr2: 55,343,281 – 55,353,391 | **Chr1**:31,164,985 – 31,168,937 | Chr2: 56,052,607 – 56,055,444 | Chr2: 56,187,271 – 56,197,647 |

**Fig. S4** Pairwise whole-genome Circos alignments among *Fagopyrum esculentum* accessions Fea, KK8, and KK5. Circos plots show genome-wide alignments between Fea and KK8 (left), Fea and KK5 (middle), and KK8 and KK5 (right). Blue links represent direct alignments connecting collinear regions, while orange links represent inverted alignments. Alignments shorter than 150 kb were filtered out. Outer tracks represent the eight chromosomes of each genome assembly.

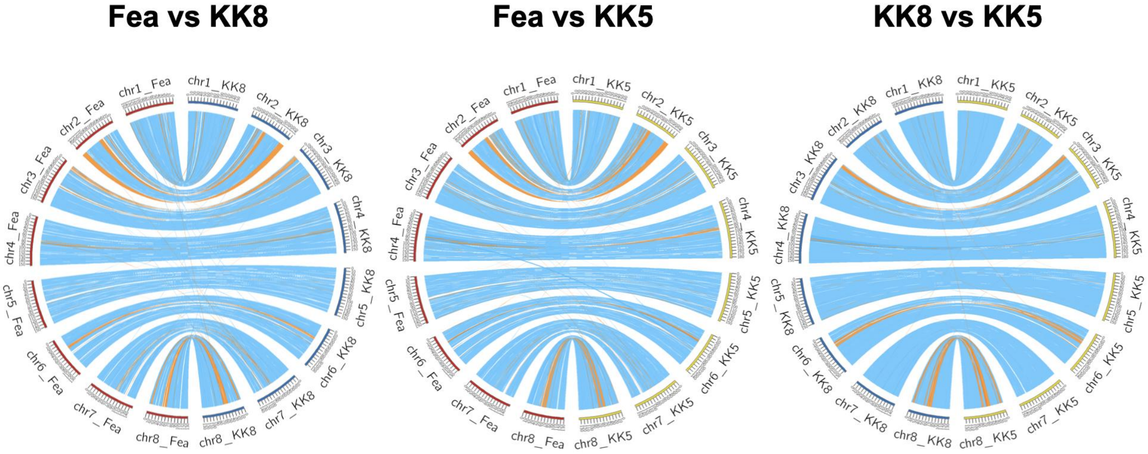


**Fig. S5** Circos plots of minimap2 alignments for line KK5 against SS-Fea and LS accessions. **(a)** Alignments between Fea (chromosome 1, 29.5–35 Mb; chromosome 2, 49–60 Mb) and KK5 (chromosome 1, 28–35 Mb; chromosome 2, 49–57 Mb). Green line indicates the translocation segment; *S-ELF3* is highlighted in yellow. **(b)** Alignments between LS scaffold 21180 (2–6 Mb) and KK5 chromosome 2 (52–56 Mb). Blue and orange lines represent direct and inverted alignments, respectively (alignments < 10 kb filtered out). Outer histograms show total repeat density (RepeatMasker) in 10-kb bins.

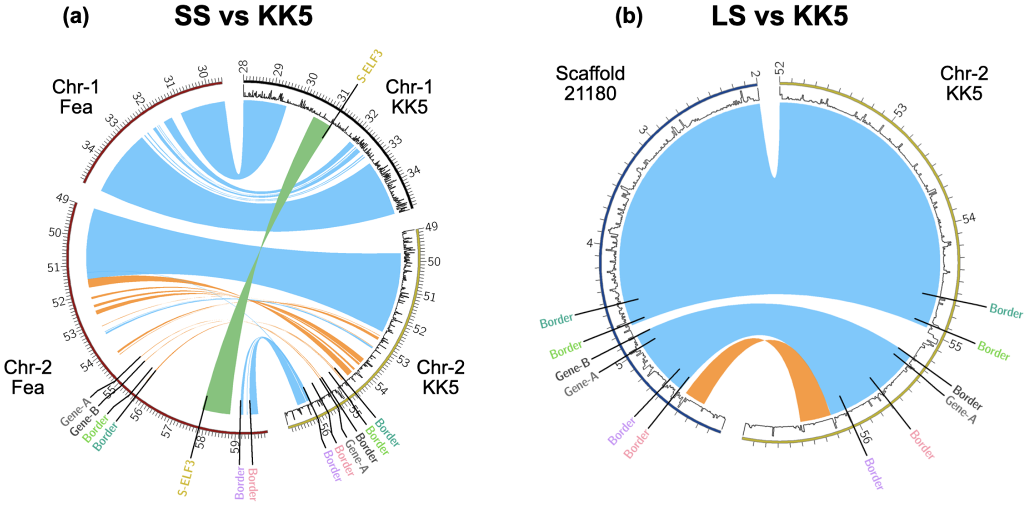

**Fig. S6** BLAST dot plots comparing the *S*-locus insertion region on chromosome 1 of KK8 with *Fagopyrum esculentum* accessions and haplotypes. **(a)** Fea chromosome 2 (*S*-locus region, 55.56–59.24 Mb) vs KK8 chromosome 1 (between borders, 29.7–32.48 Mb). **(b)** Fea chromosome 1 (30.96–31.58 Mb) vs KK8 chromosome 1 (29.7–32.48 Mb). **(c)** Pintian4 chromosome 1 (33.6–35.1 Mb) vs KK8 chromosome 1 (29.7–32.48 Mb). **(d)** Tuka haplotype 1 (Tuka-h1) chromosome 1 (29.9–31.6 Mb) vs KK8 chromosome 1 (29.7–32.48 Mb). **(e)** Tuka haplotype 2 (Tuka-h2) chromosome 1 (28–30 Mb) vs KK8 chromosome 1 (29.7–32.48 Mb). **(f)** KK5 chromosome 1 (29.49–32.06 Mb) vs KK8 chromosome 1 (29.8–32.38 Mb). Alignments were generated using BLAST and filtered at ≥ 95% sequence identity; color scale indicates sequence identity.

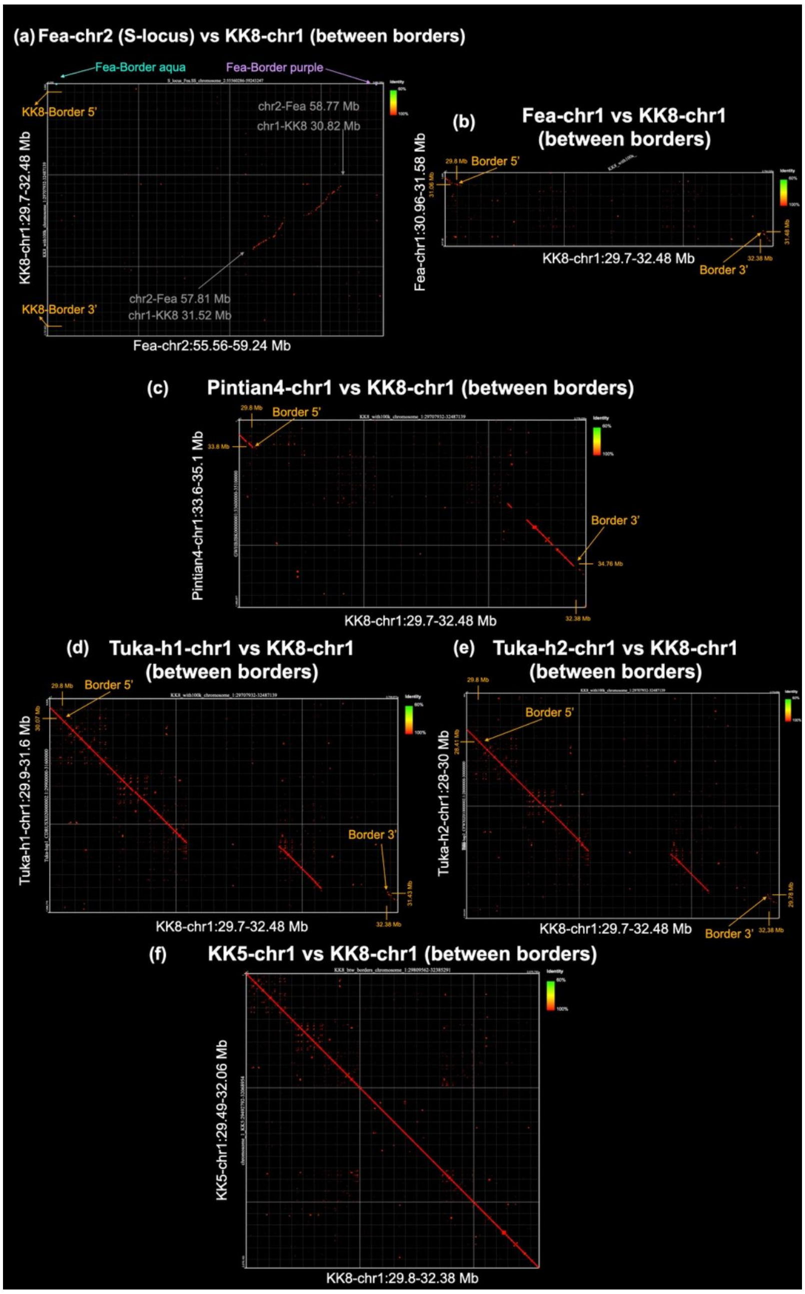

**Fig. S7** Genome-wide SNP divergence between KK8 chromosomes (chromosome_1 to chromosome_8) and mapped KK5 reads, calculated in 2-Mb sliding windows with a step size of 400 kb. SNP divergence was calculated as the percentage of high-confidence SNP sites carrying exclusively non-reference alleles relative to the number of nucleotide positions with non-zero read coverage, excluding insertion–deletion events. Windows with no read coverage were assigned a divergence value of zero. Dashed lines represent the arithmetic mean of window-specific divergence values for each chromosome.

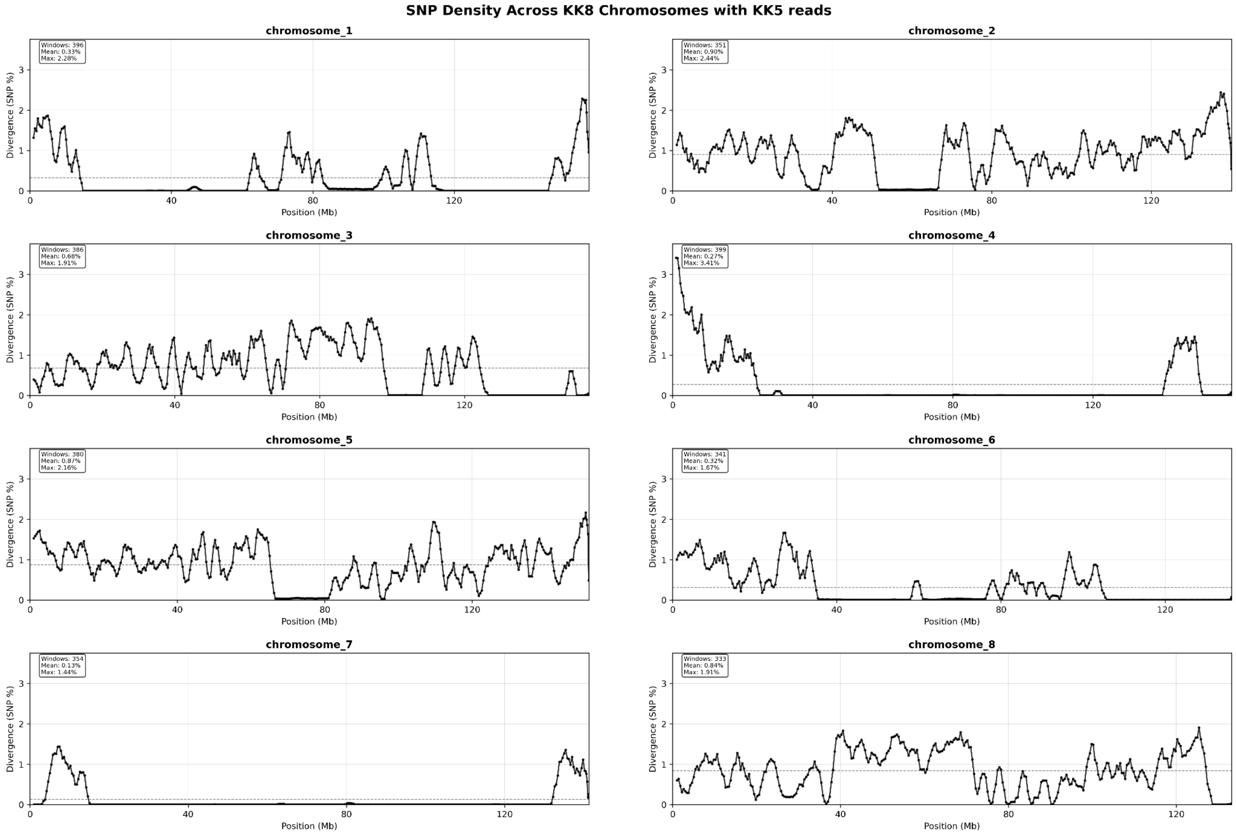

**Fig. S8** Read coverage across the translocated region and flanking sequences on chromosome 1 (29–34 Mb) in Fea (SS), KK8, and KK5. Coverage depth was calculated in 1,000-bp windows with a 1-bp step using reads filtered for ≥90% sequence identity and ≥90% read length alignment, with each panel plotted on an independent y-axis scale. Dashed horizontal lines indicate mean coverage, and vertical dashed green lines mark insertion region boundaries. **(a)** Fea (SS) reads mapped to chromosome 1. **(b)** KK8 reads mapped to chromosome 1. **(c)** KK5 reads mapped to chromosome 1.

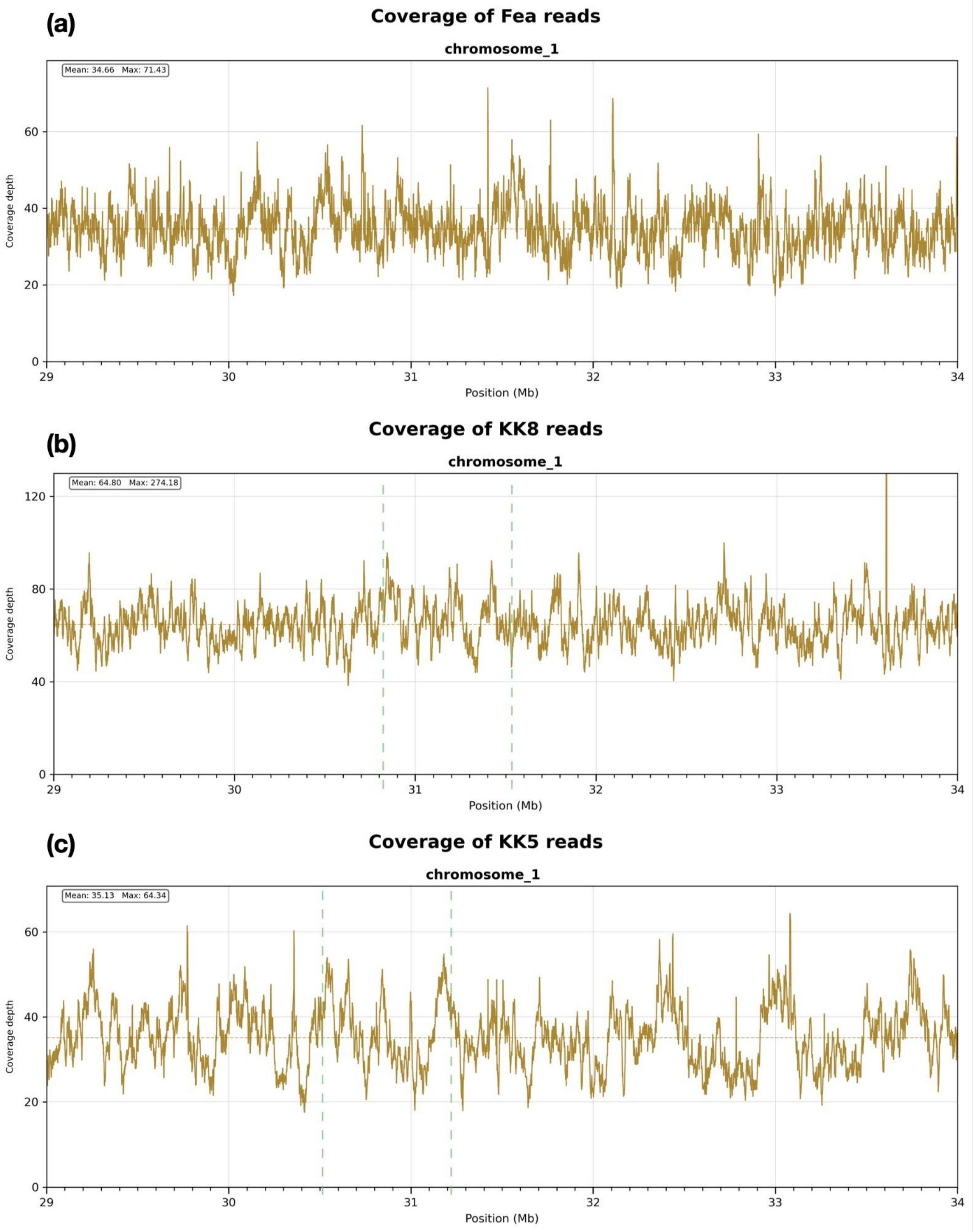

**Fig. S9** Mean normalized expression of *S*-locus, flanking, and border genes across flowers and inflorescences in LS, SS, KK8, and KK5. Read counts from flowers and inflorescences were jointly normalized using DESeq2 size factors and averaged across biological replicates (values rounded to two decimal places; KK5 data shown for inflorescences). Color shading reflects expression intensity from low (blue) to high (red).

| Gene | LS (Flowers) | LS (Inflorescences) | SS (Flowers) | SS (Inflorescences) | KK8 (Flowers) | KK8 (Inflorescences) | KK5 (Inflorescences) |
| --- | --- | --- | --- | --- | --- | --- | --- |
| **Gene-A (g4720)** | 542.85 | 539.54 | 624.12 | 592.97 | 619.08 | 625.54 | 536.82 |
| **Gene-B (g4721)** | 54.51 | 50.75 | 89.17 | 81.25 | 73.53 | 89.78 | 79.16 |
| **Border green (g4722)** | 620.05 | 413.21 | 498.36 | 506.42 | 462.53 | 404.83 | 428.51 |
| **g4723** | 0.00 | 0.00 | 0.50 | 0.00 | 0.00 | 0.00 | 0.00 |
| **Border aqua (g4724)** | 614.82 | 635.74 | 685.39 | 523.55 | 582.65 | 493.07 | 483.77 |
| **g4725** | 7.26 | 5.85 | 23.48 | 66.50 | 3.20 | 0.00 | 1.76 |
| **g4726** | 0.48 | 1.92 | 70.33 | 119.99 | 1.60 | 1.04 | 0.00 |
| **g4727** | 0.00 | 0.00 | 0.00 | 0.52 | 0.00 | 0.44 | 0.00 |
| **g4728** | 0.00 | 0.00 | 0.00 | 0.00 | 0.00 | 0.00 | 0.00 |
| **g4729** | 1.82 | 4.01 | 0.00 | 1.01 | 0.00 | 0.00 | 0.00 |
| **S-ELF3 (g4730)** | 0.00 | 0.96 | 95.98 | 111.60 | 242.71 | 278.40 | 103.97 |
| **Border purple (g4731)** | 476.11 | 470.32 | 445.04 | 471.84 | 428.18 | 486.31 | 424.18 |
| **Border pink (g4732)** | 1,070.43 | 844.81 | 1,029.25 | 916.71 | 1,039.97 | 914.06 | 850.47 |

**Fig. S10** Proportional Venn diagrams showing overlaps of differentially expressed genes across tissues and homostylous lines in *Fagopyrum esculentum*. Each panel (a–g) shows proportional Venn diagrams representing total, upregulated, and downregulated differentially expressed genes (DEGs) across the following comparisons: (a) LS vs SS (inflorescences and flowers); (b) KK8 vs SS (inflorescences and flowers); (c) KK8 vs LS (inflorescences and flowers); (d) HS vs SS (KK8 vs SS and KK5 vs SS); (e) HS vs LS (KK8 vs LS and KK5 vs LS); (f) HS LS-like expression profiles (KK8 and KK5); and (g) HS SS-like expression profiles (KK8 and KK5). Gene lists corresponding to the individual sets and their intersections are provided in Table S3 (panels a–e) and Table S5 (panels f and g). Circle areas are proportional to set sizes, with independent scaling applied to each Venn diagram. Overlap significance was assessed using Fisher's exact test; values shown as 0 on the diagrams correspond to $P < 1 \times 10^{-300}$ (below the numerical precision limit of the statistical software, reported as $P < 1 \times 10^{-300}$ in the text).

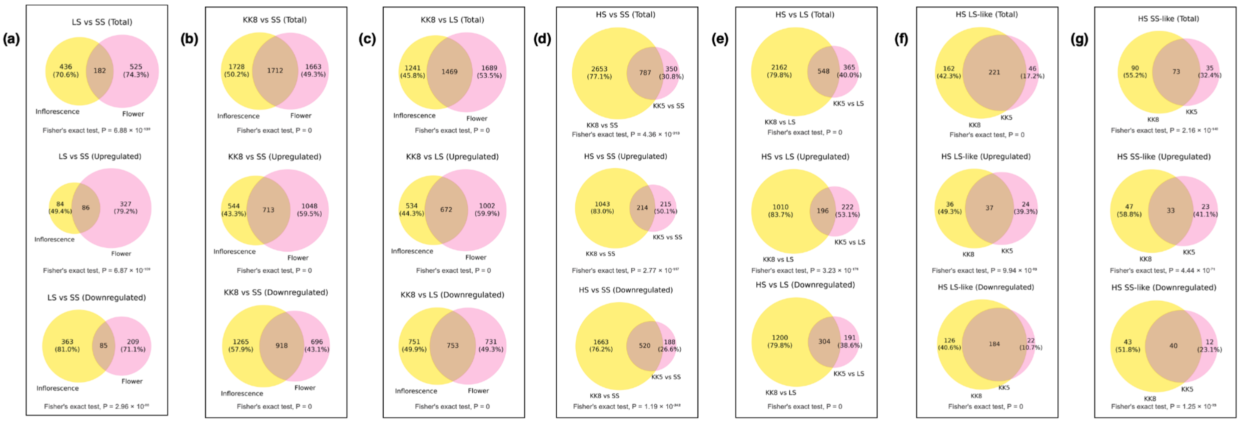

**Fig. S11** Venn diagrams illustrate the derivation of directional LS-like and SS-like differentially expressed gene profiles in inflorescences and flowers of the homostylous line KK8. LS-like genes were defined as genes showing the same direction of differential expression in KK8 vs SS and LS vs SS comparisons, whereas SS-like genes showed the same direction of differential expression in KK8 vs LS and SS vs LS comparisons. The analysis was performed separately for (a) inflorescences and (b) flowers. The resulting profiles represent directional correspondence between comparisons and may overlap; they do not imply equal expression levels.

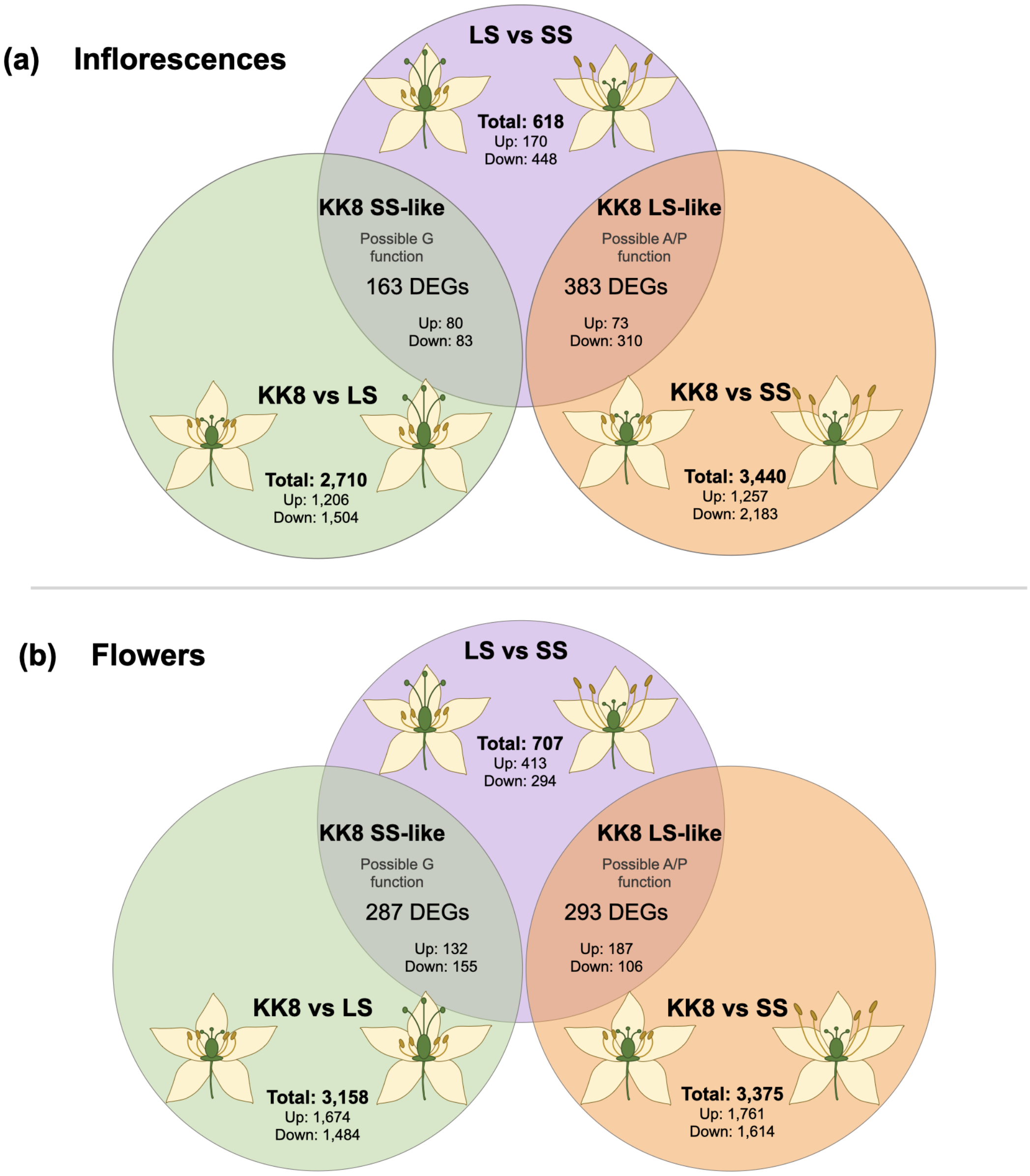

**Fig. S12** Venn diagram illustrating the derivation of directional LS-like and SS-like differentially expressed gene profiles in inflorescences of the homostylous line KK5. LS-like genes were defined as genes showing the same direction of differential expression in KK5 vs SS and LS vs SS comparisons, whereas SS-like genes showed the same direction of differential expression in KK5 vs LS and SS vs LS comparisons. The resulting profiles represent directional correspondence between comparisons and may overlap; they do not imply equal expression levels.

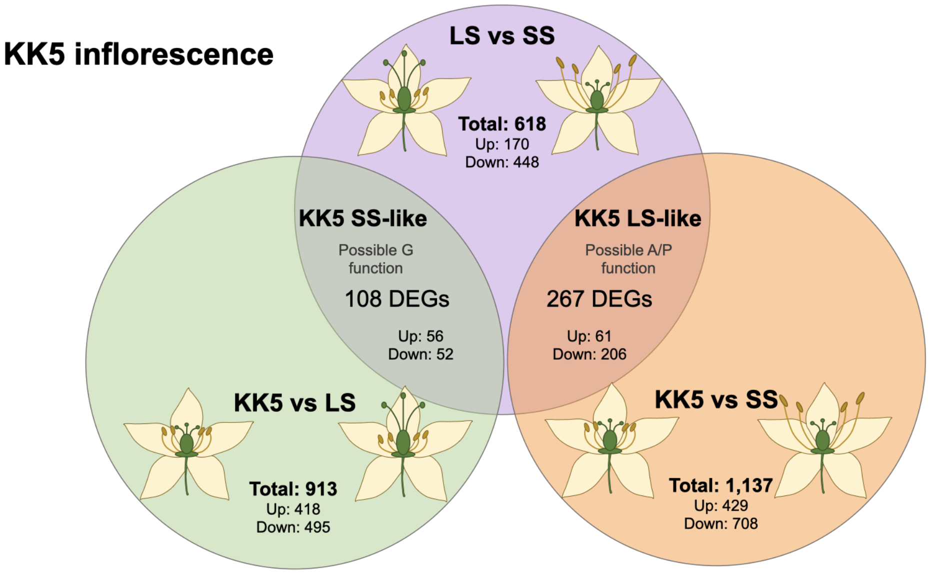


**Table S1** Summary of Oxford Nanopore sequencing read statistics for *Fagopyrum esculentum* accessions.

**Table S2** Genomic coordinates of orthologous genes across the insertion border region on chromosome 1 in KK8, KK5, and Fea (SS) corresponding to Fig. 3e. Rows represent orthogroups identified with OrthoFinder across KK8, KK5, and Fea (SS), including flanking and border loci (Border-5' and Border-3') and the translocated S-ELF3 copy (Fesc_KK8_g1295 / Fesc_KK5_g1225 / Fesc_anc_g4730), with chromosome, start, and stop coordinates reported for each assembly; dashes indicate absence of a corresponding gene in Fea (SS).

**Table S3** Differentially expressed genes (DEGs) across pairwise comparisons and set intersections in inflorescences and flowers (filtered at adjusted $p < 0.05$ and $|log2FoldChange| > 1$; both upregulated and downregulated genes are included on each sheet). Pairwise comparison sheets correspond to individual contrasts (gene counts in parentheses): Shin-

LS_vs_Shin-SS_infl (618), Shin-LS_vs_Shin-SS_flw (707), KK8_vs_Shin-LS_infl (2,710), KK8_vs_Shin-LS_flw (3,158), KK8_vs_Shin-SS_infl (3,440), KK8_vs_Shin-SS_flw (3,375), KK5_vs_Shin-LS_infl (913), and KK5_vs_Shin-SS_infl (1,137). Intersection sheets report DEGs shared across tissues or homostylous lines (corresponding to Fig. S10a-S10e): LS_vs_SS_intersec_infl.flw (171), KK8_vs_LS_intersec_infl.flw (1,425), KK8_vs_SS_intersec_infl.flw (1,631), HS_vs_LS_intersec_KK8.KK5 (500), and HS_vs_SS_intersec_KK8.KK5 (734). Columns report DESeq2 statistics (baseMean, log2FoldChange, padj, and Regulation), BLAST hit descriptions (Protein_blast_hit_description), protein descriptions obtained using PANNZER2 (desc_GO), Gene Ontology annotations (ontology_desc), alignment metrics (sseqid, pident, length, evalue, bitscore), genomic coordinates (chromosome, start, stop, strain) and transcript metrics (cds_len, exon_num, transcript). For simplicity, chromosome identifiers of the Fea reference genome are reported in a shortened form (e.g. chromosome_1) rather than as the sequence identifiers in the deposited genome assembly, and gene identifiers are provided without their original prefixes (e.g. g1).

**Table S4** Gene Ontology (GO) enrichment and GOMCL semantic clustering for upregulated and downregulated differentially expressed genes from pairwise comparisons in inflorescences and flowers, based on the DEG sets presented in Table S3. Gene Ontology (GO) overrepresentation analysis was performed using GOATOOLS, with Benjamini–Hochberg correction for multiple testing. Only significantly enriched GO terms (FDR $< 0.05$) are reported. Dashes indicate comparisons for which no significantly enriched GO terms were identified. Sheets with the suffix _cl contain semantic clusters generated using GOMCL based on the enriched GO terms and their associated differentially expressed gene sets. The worksheets report GO term identifiers and descriptions, GO categories (biological process, BP; cellular component, CC; molecular function, MF), enrichment statistics, and the corresponding genes.

**Table S5** Differentially expressed genes assigned to LS-like and SS-like expression profiles in homostylous lines KK8 and KK5. Genes were selected using an adjusted P-value $< 0.05$ and |log2FoldChange| $> 1$. Separate worksheets contain genes assigned to LS-like and SS-like expression profiles in inflorescences and flowers of KK8 and inflorescences of KK5. Additional intersection worksheets report genes shared between KK8 and KK5 within the LS-like and SS-like sets. Both upregulated and downregulated genes are included. Columns report gene identifiers, DESeq2 statistics (baseMean, log2FoldChange, padj, and Regulation),

BLAST hit descriptions (Protein_blast_hit_description), protein descriptions obtained using PANNZER2 (desc_GO), Gene Ontology annotations (ontology_desc), genomic coordinates (chromosome, start, stop, and strain), transcript characteristics (cds_len, exon_num, and transcript), and BLAST alignment metrics (sseqid, pident, length, evalue, and bitscore). For simplicity, chromosome identifiers of the Fea reference genome are reported in a shortened form (e.g. chromosome_1) rather than as the sequence identifiers in the deposited genome assembly, and gene identifiers are provided without their original prefixes (e.g. g1).

**Table S6** Gene Ontology enrichment analysis of genes assigned to LS-like and SS-like expression profiles and their intersections in homostylous lines KK8 and KK5, based on the gene sets presented in Table S5. Gene Ontology (GO) overrepresentation analysis was performed using GOATOOLS for the gene sets presented in Table S5, with Benjamini–Hochberg correction for multiple testing. Only significantly enriched GO terms ($FDR < 0.05$) are reported. Separate worksheets present enrichment results for upregulated and downregulated gene sets, corresponding to LS-like and SS-like expression profiles in inflorescences and flowers, as well as shared gene sets between KK8 and KK5. Columns report GO term identifiers (# GO), GO categories (NS; biological process, BP; cellular component, CC; molecular function, MF), enrichment direction, GO term descriptions, study and population ratios, uncorrected and adjusted P-values, GO term depth, study counts, and the corresponding genes (study_items).
